# The nuclear speckle scaffold SRRM2 controls STAT2 splicing and innate immune gene expression during viral infection

**DOI:** 10.64898/2026.12.08.772343

**Authors:** Sherzod A. Tokamov, Rakesh Sarkar, Devon Jeltema, Britt A. Glaunsinger

**Affiliations:** Plant and Microbial Biology, University of California, Berkeley, CA, USA 94720; Department of Molecular and Cell Biology, University of California, Berkeley, CA, USA 94720; Howard Hughes Medical Institute, Berkeley, CA, USA 94720

## Abstract

Nuclear speckles are dynamic membraneless organelles that integrate multiple gene regulatory activities. During infection, they undergo dramatic remodeling and localize near viral replication compartments. Here, we investigated their role in the innate immune response by fusing a degron tag to SRRM2, a core nuclear speckle scaffold protein, at its endogenous locus to enable rapid depletion. Loss of SRRM2 during interferon treatment or lytic Kaposi’s sarcoma-associated herpesvirus (KSHV) infection significantly downregulated interferon-stimulated genes (ISGs) and enhanced viral replication. This resulted from increased retention of the terminal intron in *STAT2*, generating a truncated, dominant-negative STAT2 variant. One of the most strongly downregulated ISGs was UBA7, the E1 enzyme required for ISG15 conjugation to substrate proteins as part of the antiviral response, which played a prominent role in restricting KSHV virion production. These findings link nuclear speckles to innate immunity and highlight *STAT2* splicing as a critical point of immune control.

---

When cells detect a pathogen, such as a virus, they produce and secrete type I interferons (IFN-Is), which play a central role in activating antiviral gene expression in neighboring cells. IFNs bind to cell surface receptors, triggering the phosphorylation, heterodimerization, and nuclear translocation of the transcription factors STAT1 and STAT2 (*1*). Together with interferon regulatory factor 9 (IRF9), this complex binds to the interferon stimulated response element to turn on the expression of hundreds of genes, termed interferon-stimulated genes (ISGs), that broadly function in antiviral immunity (*2*).

Although ISG induction is often examined at the level of signal transduction and transcription, extensive splicing regulation occurs during IFN-I responses (*3*), generating transcript diversity that can alter protein production and function. Such rapid, stimulus-based coordination of transcription and RNA processing involves dynamic nuclear partitioning into membraneless organelle-like structures that coordinate aspects of gene regulation. A notable example is nuclear speckles, which are hubs enriched in pre-mRNA processing factors. A principal nuclear speckle scaffold is serine/arginine repetitive matrix 2 (SRRM2), a spliceosome-associated protein that, together with SON, maintains speckle integrity and regulates the splicing of subsets of cellular transcripts (*4–7*). SRRM2-dependent splicing has been linked to innate immune gene expression in uninfected monocytes, suggesting it may be relevant to modulating immune competence (*5*). Notably, many nuclear-replicating viruses actively remodel speckles (*8–11*). They can be co-opted by viruses to facilitate viral transcript processing and export (*8*, *11*), although it is also possible that speckle remodeling contributes to the cellular response to infection.

Nuclear speckle remodeling is prominent during lytic replication of Kaposi’s sarcoma-associated herpesvirus (KSHV) (*10*, *12*), an oncogenic gammaherpesvirus associated with Kaposi’s sarcoma and several lymphoproliferative disorders. Here, we examined how speckles influence gene regulation during KSHV replication and found that SRRM2 regulates the host antiviral program by coordinating STAT2 splicing. SRRM2 depletion promotes intron retention within the STAT2 mRNA, introducing a premature termination codon that generates a truncated, dominant-negative version of STAT2. In these cells, antiviral gene expression is suppressed while viral gene expression is increased. One of the most strongly repressed ISGs in SRRM2-depleted cells is UBA7, the E1 ligase required for ISGylation, a host innate immune mechanism that involves proteome-wide modification with a ubiquitin-like protein, ISG15. This leads to a global decrease in ISGylation and increased viral replication. The role of SRRM2 in supporting antiviral gene induction and ISGylation was also observed in IFN-treated cells, indicating its importance extends beyond KSHV infection. Our data uncover a critical role for SRRM2 in coordinating innate immune responses and suggest that speckles are an important nexus coordinating infection-associated gene regulation.

## RESULTS

### SRRM2 degradation downregulates the host innate immune response

Nuclear speckles frequently localize adjacent to viral replication compartments (vRCs) during infection with nuclear-replicating viruses and have been implicated as scaffolds that coordinate viral gene expression (*10–12*). This proximity to viral vRCs is evident during lytic replication of Kaposi’s sarcoma-associated herpesvirus (KSHV) (Fig. 1A), where speckles become circular, fewer in number, and enriched for the core speckle scaffold protein SRRM2 as infection progresses (Fig. S1A-D). Notably, speckles localize near vRCs, which are detected as regions of the nucleus depleted of Hoechst staining due to the relatively uncompacted viral DNA and enriched for EdU, which is specifically incorporated into replicating viral genomes because KSHV inhibits host DNA synthesis (*13–15*). Speckle proximity to KSHV vRCs is not random, as their distribution was distinct from simulations in which speckles were allowed to localize randomly throughout the nucleus (either including or excluding the interior of vRCs) (Fig. 1B). Thus, speckles are positioned specifically near KSHV vRCs, where they may function as scaffolds to coordinate viral gene expression, as previously reported (*10*, *11*), and/or cellular responses to infection, a possibility that has not been evaluated.

**Figure 1.**
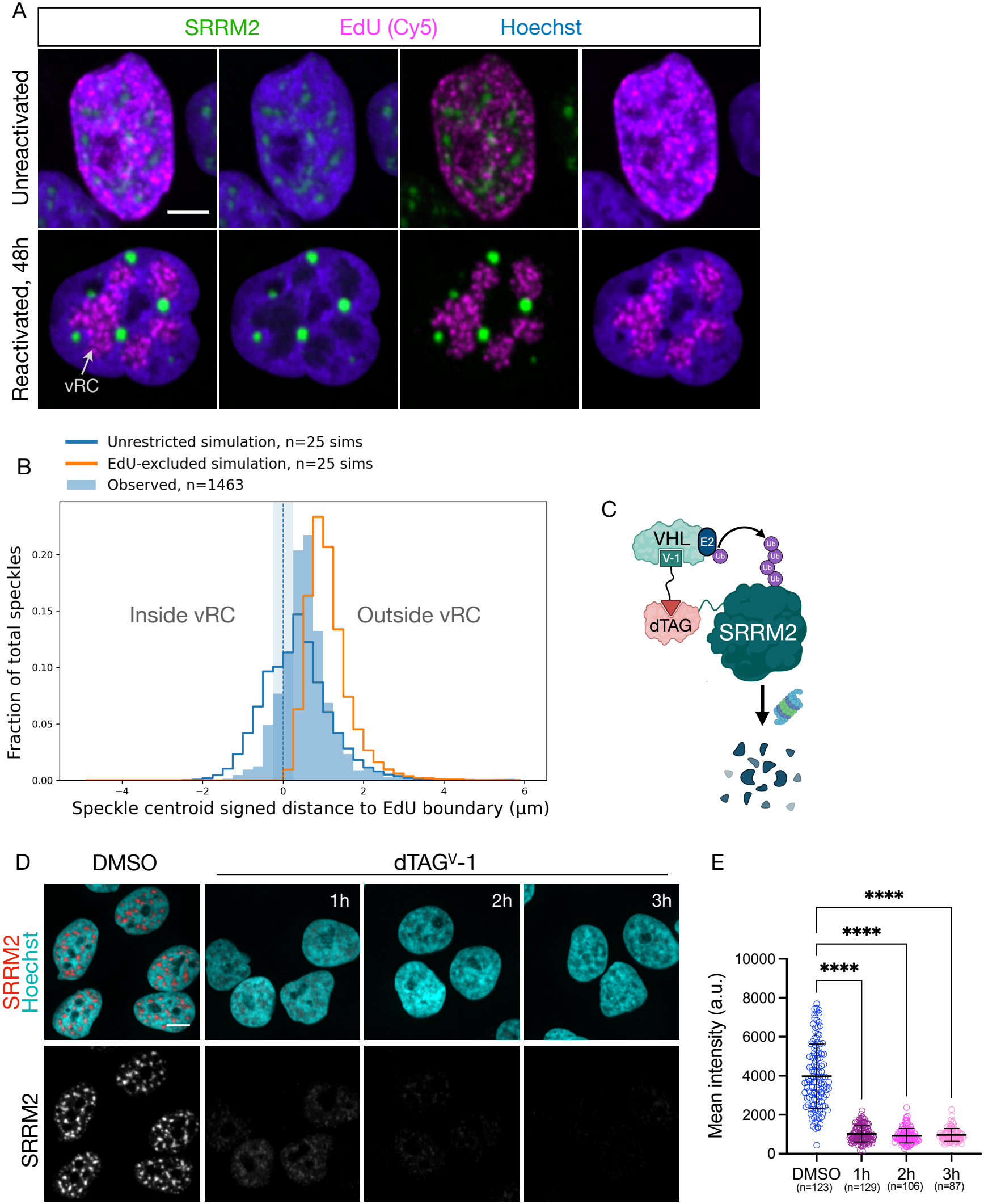
SRRM2-enriched nuclear speckles are specifically positioned near KSHV viral replication compartments. **(A)** Confocal images of unreactivated and reactivated iSLK.BAC16 cells labeled for newly synthesized viral DNA (EdU), speckles (immunostained with anti-SRRM2 antibodies), and host total DNA (Hoechst); scale bar = 5 µm. **(B)** Quantification of speckle distribution with respect to vRCs. Speckle centroid positions were measured relative to the EdU-labeled vRC boundary (observed). This distribution was compared with simulations in which entire 3D segmented speckle objects were randomly relocated throughout each nucleus, either including vRCs (unrestricted simulation) or excluding vRCs (EdU-excluded simulation), with 50 simulations per condition. The dashed line indicates the speckle-vRC boundary, with the shading around the boundary showing 0.25 µm uncertainty area due to the diffraction limit. **(C)** A diagram depicting how endogenous SRRM2-dTAG fusion protein is targeted for degradation in the presence of dTAG^V^-1 ligand. **(D)** Confocal images of iSLK.BAC16 SRRM2-dTAG cells treated with DMSO or dTAG^V^-1 for the indicated duration. **(E)** Quantification of SRRM2 intensity under the conditions shown in **(D)**; scale bar = 5 µm.

To test their role in coordinating gene regulation during KSHV replication, we fused the core nuclear speckle scaffold SRRM2 to the FKBP12^F36V^ degron tag (dTAG) at its endogenous locus using CRISPR/Cas9. The dTAG system enables acute depletion of a target protein using a heterobifunctional molecule, dTAG^V^-1, which binds dTAG and recruits the VHL E3 ubiquitin ligase to the target protein (Fig. 1C) (*16*, *17*). We engineered the SRRM2-dTAG in iSLK.BAC16 cells (*18*, *19*), which contain the KSHV genome in a latent state that can be reactivated by treatment with sodium butyrate and doxycycline to induce expression of the viral lytic transactivator (RTA). SRRM2 abundance dropped significantly within 1h of treatment with dTAG^V^-1, reaching maximum degradation at 3h (Figure 1D and E).

In unreactivated cells, SRRM2 degradation led to relatively mild changes in host gene expression as measured by bulk RNA sequencing (RNAseq), with ∼200 genes differentially expressed between dTAG^V^-1 and DMSO treatments (Fig. 2A). Of those, the downregulated genes were enriched for complement system components and cell surface-associated proteins (Fig. S2A), while upregulated genes were mostly enriched for amino acid transporters. In contrast, at 48 hours post KSHV reactivation (hpr), cellular gene expression significantly decreased upon SRRM2 degradation compared with DMSO treatment, with 1654 downregulated genes and only 25 upregulated genes (Fig. 2B). This pronounced SRRM2 dependency was not observed at 12 hpr and 24 hpr, suggesting that there is a shift in the requirement for SRRM2 between early and mid-stages of the ∼72h KSHV lytic infection cycle (Fig. S2B and C). The downregulated genes at 48 hpr contained shorter introns and significantly higher GC content (Figs. S2D-F), consistent with recent reports that speckles might preferentially regulate genes with such features (*7*).

**Figure 2.**
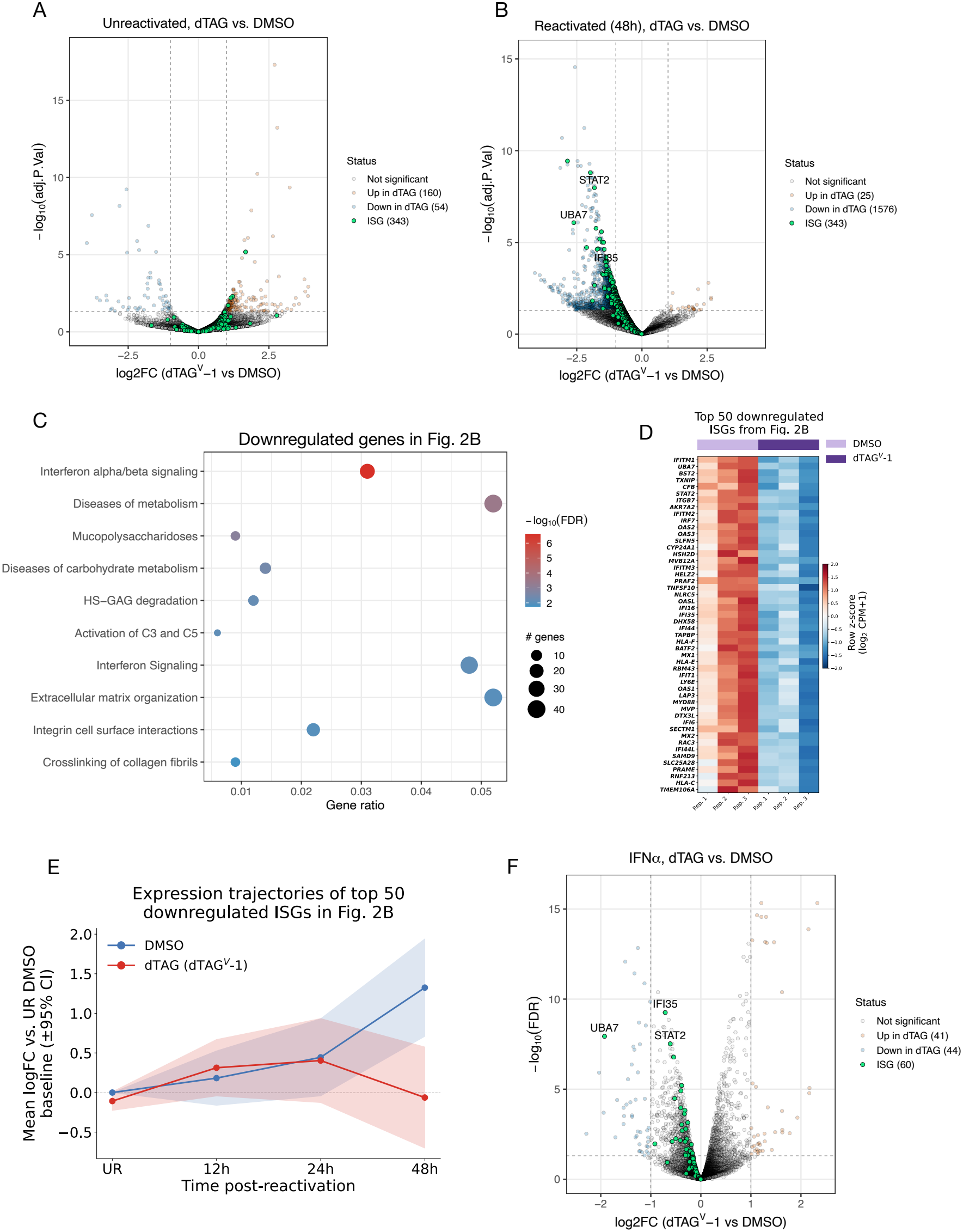
SRRM2 degradation leads to global downregulation of ISG expression. **(A and B)** Volcano plots of differentially expressed genes in unreactivated or reactivated iSLK.BAC16 cells containing the SRRM2-dTAG 48 hpr, comparing dTAG^V^-1 vs. DMSO treatment. Green points mark ISGs. **(C)** Reactome pathway analysis of genes significantly downregulated in reactivated cells upon SRRM2 degradation. **(D)** A heatmap comparing the expression change in the top downregulated ISGs at 48 hpr upon SRRM2 degradation with dTAG^V^-1. **(E)** A trajectory plot comparing the expression of the ISGs analyzed in **(D)** across the lytic cycle with DMSO (blue) or dTAG^V^-1 (red) treatment. **(F)** A volcano plot of differentially expressed genes under IFNα treatment comparing dTAG^V^-1 vs. DMSO conditions, with downregulated ISGs highlighted in green.

Reactome pathway analysis revealed that genes involved in interferon α/β signaling were strongly enriched among the downregulated genes at 48 hpr (Figs. 2B and C), suggesting a weakened innate immune response. In the set of SRRM2-dependent genes that were induced by KSHV reactivation, enrichment for immune genes was even greater (Fig. S3A). Indeed, many ISGs were downregulated upon SRRM2 degradation in reactivated cells (Fig. 2D), a trend we validated by RT-qPCR (Fig. S3B). Plotting their temporal trajectories suggested that, in contrast to other downregulated genes (Fig. S3C and D), ISGs were normally induced at 24-48 hpr, and this induction was blunted by SRRM2 degradation (Fig. 2E). To test whether the role of SRRM2 in promoting ISG expression was KSHV replication-specific or common to other immune-inducing stimuli, we performed 3’ RNAseq on unreactivated cells stimulated with IFNα for 12h with or without SRRM2 degradation by dTAG treatment. Although the magnitude of the differences was milder, SRRM2 degradation again dampened ISG expression in a subset of ISGs, supporting role for this core speckle protein in innate immune gene expression (Fig. 2F).

### SRRM2 depletion increases KSHV gene expression and replication

To test whether SRRM2 plays an antiviral role, we evaluated the impact of dTAG treatment beginning 3h prior to reactivation on KSHV genome replication, as measured by qPCR at 48 hpr, and virion production, as measured by flow cytometry following supernatant transfer of the GFP-expressing virus to recipient cells at 72 hpr (Fig. S4A). Indeed, both KSHV DNA replication and virion output were significantly increased in SRRM2-depleted cells (Fig. 3A and B). Treatment of WT iSLK BAC16 cells lacking the dTAG fusion with dTAG^V^-1 ligand had no effect on viral DNA replication (Fig. S4B), indicating that the phenotypes we observed were specific to SRRM2 degradation. Virion production was also increased upon siRNA-mediated knockdown of SRRM2 in WT iSLK.BAC16 cells (Fig. S4C). Additionally, in the KSHV-positive B cell line, TRExRTA BCBL-1 (*20*), siRNA-mediated SRRM2 depletion caused upregulation of the early KSHV gene ORF68 and the late KSHV gene K8.1 as measured by RT-qPCR (Figs. S4D and S4E).

**Figure 3.**
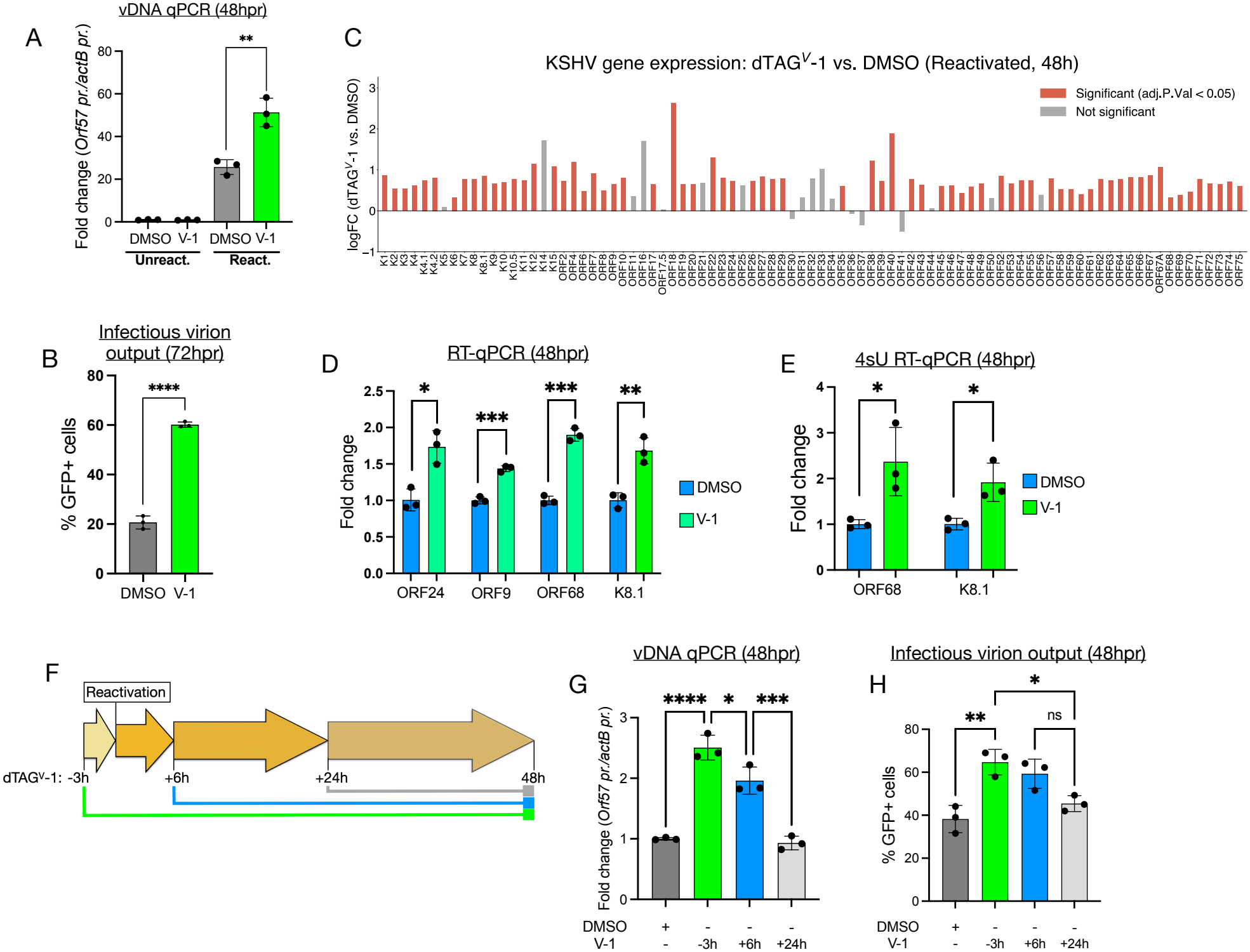
SRRM2 degradation early in the KSHV lytic cycle increases viral gene expression and infectious virion output. **(A)** Quantification of KSHV genome copy number by qPCR in iSLK.BAC16 cells that were unreactivated or reactivated (48h hpr) under DMSO and dTAG^V^-1 treatment. **(B)** Quantification of relative infectious virion production at 72 hpr from DMSO and dTAG^V^-1 treated cells, as measured by supernatant transfer assay. **(C)** Differential expression across ERCC spike-in-normalized KSHV genes at 48 hpr comparing dTAG^V^-1 vs. DMSO. **(D)** Validation of viral gene upregulation upon SRRM2 degradation by RT-qPCR. **(E)** Quantification of nascent viral mRNA expression upon SRRM2 degradation by 4sU RT-qPCR. **(F)** A schematic showing the time points of dTAG^V^-1 treatment with respect to reactivation used to analyze the requirement for SRRM2 across the KSHV lytic cycle. **(G)** Quantification of KSHV genome replication by qPCR under conditions schematized in **(F)**. **(H)** Quantification of relative KSHV virion output by supernatant transfer under conditions schematized in **(F)**.

Consistent with increased virion production, bulk RNA-seq showed elevated total KSHV read counts upon dTAG-mediated SRRM2 degradation in the iSLK.BAC16 cells (Fig. S4F). Spike-in control-normalized differential gene expression analysis confirmed that SRRM2 degradation led to elevated expression of most KSHV genes at 48 hpr (Fig. 3C), which we validated by RT-qPCR for KSHV genes from different kinetic classes (*ORF24, ORF9, ORF68, and K8.1*) (Fig. 3D). RT-qPCR on purified nascent mRNA following 4-thiouridine (4sU) pulse labeling indicated that KSHV targets were upregulated at the transcriptional level following SRRM2 degradation (Fig. 3E). Thus, SRRM2 activity restricts KSHV lytic replication, in agreement with the immune gene expression data.

One benefit of the dTAG system is the ability to temporally resolve SRRM2 function by acutely depleting it at distinct stages of infection. To this end, we added the dTAG ligand at different stages of the KSHV lifecycle, including 3h prior to reactivation (−3h; as we had done in our above experiments), as well as 6h post-reactivation (+6h) and at the start of viral DNA replication (+24h) (Fig 3F). After addition, we kept dTAG^V^-1 ligand in the media throughout reactivation to ensure continuous degradation of SRRM2. Degrading SRRM2 at +6h also led to increased viral lytic output, but the effect was weaker compared to depletion prior to reactivation (−3h). In contrast, degrading SRRM2 24 h post-reactivation had no effect on viral replication (Figs. 3G and H). This stage-dependent phenotype was also evident at the RNA level, as both *ORF68* and *K8.1* increased when SRRM2 was degraded at −3h but not at +6h or +24h (Figs. S4G and H). Importantly, *ORF50* (RTA) expression was not affected when SRRM2 was degraded at −3h or +6h and declined slightly at +24h, indicating that the effects of SRRM2 depletion are not due to increased expression of the lytic transactivator (Fig. S4I). These observations suggest that SRRM2 antiviral function is confined to early stages of the KSHV lytic cycle, as might be expected for innate immune responses.

### SRRM2 degradation results in intron retention within *STAT2*, producing a dominant negative protein

Since speckles, and SRRM2 specifically, are implicated in regulating mRNA splicing, we hypothesized that SRRM2 may regulate innate immunity via a splicing-linked mechanism. Splicing analysis using rMATS (*21*) demonstrated that the overall splicing alterations upon SRRM2 degradation were infection-independent (Figs. S5A and S5B), suggesting that broad splicing disruptions were unlikely to underlie the cellular gene expression defect. However, among the ISGs, both *IRF9* and *STAT2*, key components of the ISGF3 complex responsible for inducing ISG expression, exhibited increased intron retention upon SRRM2 degradation (Fig. S5C). Intron retention is particularly consequential because it can introduce premature termination codons (PTCs), potentially directing transcripts toward nonsense-mediated decay (NMD) or, when translated, generating proteins with altered domain composition.

Intron retention was consistently evident across all conditions and time points for *STAT2* (Fig. S5D). Of the 23 *STAT2* introns, only the last intron (RI23) was retained, introducing a PTC 5bp downstream of the canonical 5’ splice site (Fig. 4A-C). Because this PTC is less than 50 nt upstream of the final exon-exon junction, it should bypass NMD surveillance (*22*). Indeed, STAT2 expression between DMSO and dTAG-treated cells remained similar until 24 hpr (Fig. 4D). However, at 24-48 hpr transition, STAT2 induction was blunted by SRRM2 degradation (Fig. 4D). Quantification of nascent RNA by RT-qPCR following 4-thiouridine (4sU) pulse-labeling and purification of labeled RNA suggested that ISGs (including *STAT2* itself) were transcriptionally downregulated (Fig. 4E).

**Figure 4.**
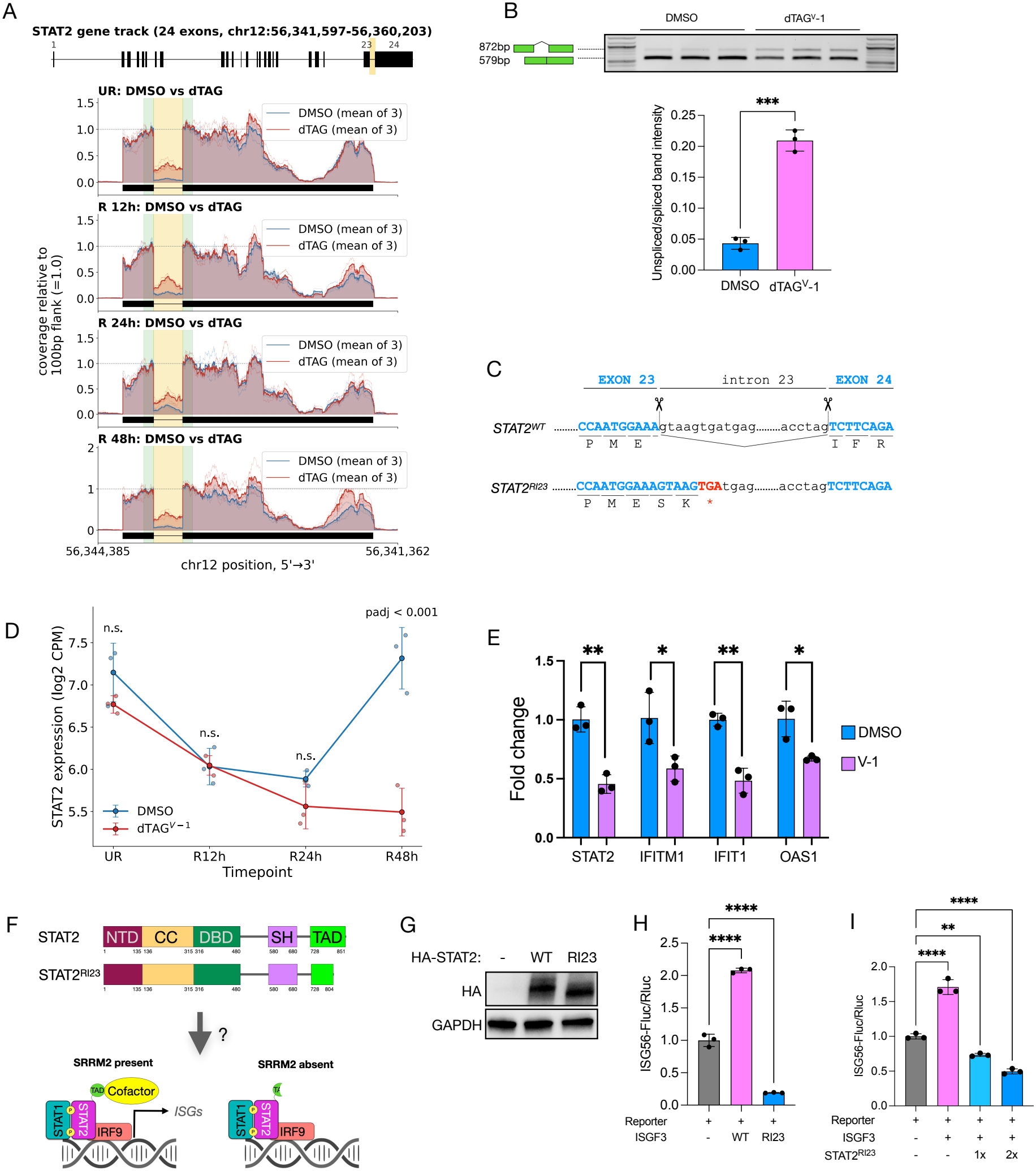
SRRM2 degradation leads to *STAT2* intron retention and production of a truncated STAT2 protein. **(A)** Normalized coverage plots of STAT2 terminal intron (intron 23) normalized to 100 bp of flanking exon reads across the KSHV lytic cycle under DMSO (blue) and dTAG^V^-1 (red) treatment. **(B)** A DNA gel of STAT2 PCR products showing isoforms lacking or retaining intron 23 upon SRRM2 degradation. The corresponding quantification shows unspliced/spliced band intensity (biological triplicates shown). **(C)** A schematic showing the premature termination codon and subsequent truncation of STAT2 introduced by intron 23 retention. **(D)** Expression trajectories of *STAT2* under DMSO (blue) and dTAG^V^-1 (red) treatment across the KSHV lytic cycle. **(E)** RT-qPCR of 4sU pulse-labeled RNA quantifying nascent mRNA expression of select ISGs in iSLK.BAC16 cells under DMSO and dTAG^V^-1 treatment at 48 hpr. **(F)** A model of how a truncation within STAT2’s TAD generated by intron retention upon SRRM2 degradation could prevent ISGF3 from activating ISG expression. **(G)** Anti-HA western blot showing exogenously expressed HA-tagged full-length or RI23 STAT2 in HEK293T cells. GAPDH served as a loading control. **(H)** Dual-luciferase assay using an ISG56 (IFIT1)-Fluc reporter (normalized to a constitutive Rluc reporter) in HEK293T cells expressing ISGF3 components (IRF9 and STAT1) with wild-type STAT2 or STAT2^RI23^. **(I)** Dual-luciferase assay in HEK293T cells transfected with wild-type ISGF3 complex supplemented with equal or double amounts of STAT2^RI23^ relative to wild-type STAT2.

RI23 removes the last 47 amino acids in STAT2 (STAT2^RI23^), truncating the C-terminal transactivation domain (TAD) (Fig. 4F). Although deletion of the STAT2 TAD does not affect its association with the ISGF3 complex, comprised of STAT1/STAT2/IRF9, or its DNA binding (*23*), it is critical for ISG expression (*23–25*). Indeed, STAT2^RI23^ failed to activate a luciferase reporter driven by the IFNα-responsive ISG56 (IFIT1) promoter in HEK293T cells despite expression at levels similar to full-length STAT2 (Fig. 4G and H). Notably, STAT2^RI23^ inhibited reporter expression even below baseline activation, suggesting a dominant-negative function. Dominant-negative activity was further supported by a titration experiment where equal or double concentrations of STAT2^RI23^ were co-transfected with a constant dosage of full-length STAT2 along with other ISGF3 components, resulting in a progressive loss of reporter induction (Fig. 4I).

Collectively, our data indicate that SRRM2 loss causes intron retention in STAT2, producing a dominant-negative STAT2^RI23^ that blocks ISG induction and thereby promotes productive KSHV lytic infection.

### SRRM2 degradation leads to reduction in global ISGylation

One innate immune pathway induced by viral infections is ISGylation, where proteins are post-translationally modified by a small ubiquitin-like protein, ISG15 (*26*). Like ubiquitylation, ISGylation proceeds through an enzymatic cascade in which the E1 enzyme UBA7 activates ISG15 and transfers it to an E2 enzyme, and an E3 ligase then transfers ISG15 from the E2 to a target substrate (Fig. 5A). We noted that upon SRRM2 depletion, the ISGF3 target *UBA7* was among the most downregulated ISGs in IFNα-treated cells (Fig. 2F).

**Figure 5.**
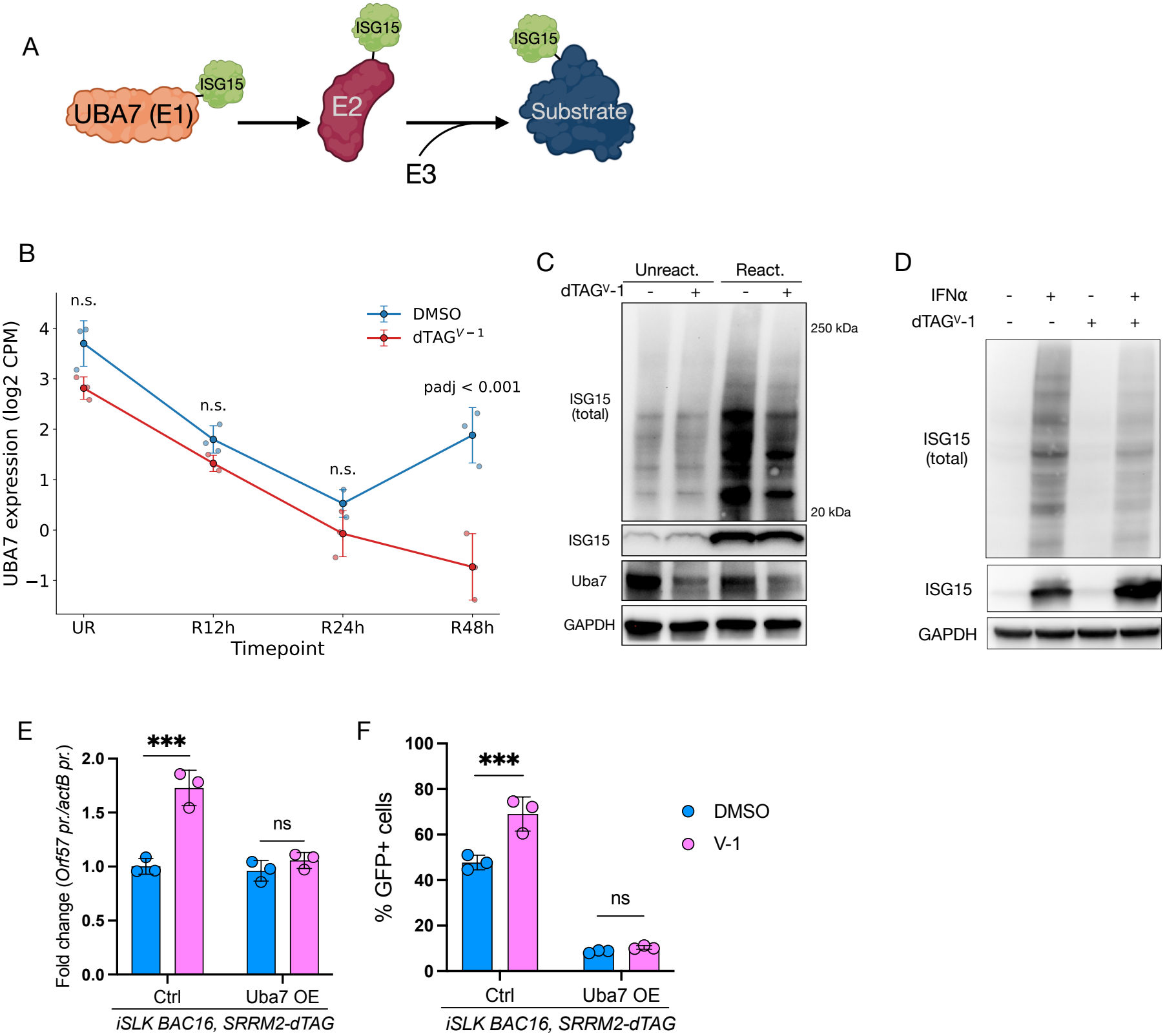
SRRM2 degradation leads to reduced global ISGylation, dampening host antiviral response. **(A)** A simplified diagram of the ISGylation cascade. **(B)** Expression trajectories of *UBA7* under DMSO (blue) and dTAG^V^-1 (red) treatment across the KSHV lytic cycle. **(C)** Western blot probing for global ISGylation in unreactivated or reactivated samples under DMSO or dTAG^V^-1 treatment. **(D)** Western blot probing for global ISGylation in control or IFNα-stimulated cells under DMSO or dTAG^V^-1 treatment. **(E)** Quantification of KSHV genome replication in reactivated parental (Ctrl) or UBA7-expressing (Uba7OE) cells under DMSO or dTAG^V^-1 treatment. **(F)** Quantification of relative virion output from reactivated parental (Ctrl) or UBA7-expressing (Uba7OE) cells under DMSO or dTAG^V^-1 treatment.

In KSHV reactivated cells, *UBA7* expression also declined significantly across lytic time points and closely matched the *STAT2* expression profile in the presence and absence of SRRM2 (Fig. 5B). Interestingly, among other ISGylation components, only HERC5, an E3 enzyme, was also downregulated at 24-48 hpr, whereas other components, including *ISG15* itself only slightly declined or remained unaltered (Fig. S6A). Consistent with the RNA-seq results, ISGylation declined globally upon SRRM2 degradation in reactivated cells and IFNα-treated cells (Figs. 5C and D), even while ISG15 levels remained relatively stable, suggesting that decreased *UBA7* expression is a key cause of this decline.

To test whether loss of UBA7 contributed to increased KSHV lytic replication and virion output, we stably overexpressed UBA7 in our iSLK BAC16 SRRM2-dTAG line and compared viral genome replication and virion output with those of the parental cell line. Although UBA7 overexpression did not affect viral DNA levels in DMSO-treated cells, it was sufficient to prevent the increase in KSHV replication under SRRM2 degradation (Fig. 5E). Even more striking, UBA7 overexpression reduced infectious virion output almost 10-fold compared to the control parental line (Fig. 5F), even though viral DNA amounts were similar between these lines. These observations suggest that the decline in ISGylation is a key antiviral mechanism downstream of SRRM2 degradation and *STAT2* intron retention.

## DISCUSSION

Speckles are critical hubs that coordinate RNA processing with transcription, but their role in enabling gene expression in response to external stimuli is an emerging paradigm. In this study, we show that a nuclear speckle scaffold SRRM2 modulates host innate immunity, both in response to lytic KSHV infection and IFN stimulation, by regulating *STAT2* splicing. Loss of SRRM2 results in the retention of *STAT2’s* terminal intron, introducing a premature termination codon and producing a STAT2^RI23^ variant partially truncated in its C-terminal TAD region. STAT2^RI23^ has a dominant negative function and dampens ISG induction, leading to more productive KSHV replication. A key downstream consequence of this misregulation is reduced UBA7 expression and a global decline in ISGylation. We show that ectopic UBA7 expression suppresses the increased KSHV virion output induced by SRRM2 depletion. Collectively, these data establish a mechanistic role for speckles in host innate immunity.

Several recent examples highlight how intron retention impacts central regulators of innate immune responses. IFNs are induced by the master transcription factor IRF7, which undergoes fourth intron retention in cells depleted of the RNA-binding protein BUD13, leading to a compromised type I IFN response and enhanced susceptibility to infection (*27*). Conversely, stimulus-regulated retention of the first intron in IRF7 introduces an alternative translation initiation site, generating an extended protein with enhanced transcriptional activation and antiviral activity (*28*). Such splicing-induced functional alternations could modulate the amplitude of the IFN response over time. Indeed, a recent analysis suggested that the ISG isoform landscape shifts from transcripts with high translational efficiency after initial stimulation to those with high intron retention and NMD sensitivity after prolonged stimulation (*3*). These observations collectively suggest that alternative splicing could adjust innate immune signaling output independently of upstream stimulation. Our findings highlight how this can be achieved through splicing of the STAT2 transcription factor.

Intron retention events in *STAT2* were also recently reported in primary lung adenocarcinoma cells, where they lead to transcriptionally inert (RI6) or dominant negative (RI12) STAT2 (*29*). Patients with higher RI12:RI6 STAT2 ratios exhibited better immunotherapy outcomes, perhaps because the dominant negative STAT2 counteracted chronic IFN-I that is associated with reduced immunotherapy efficacy. Our discovery of another dominant-negative form of STAT2, STAT^RI23^, complements this finding and identifies STAT2^RI23^ production as another potential angle for boosting immunotherapy.

A distinction between the above examples and the STAT2^RI23^ described here is its ability to evade NMD. Normally, NMD detects exon junction complex (EJC) deposition ∼50 base pairs downstream of a PTC (*30*). Since there is no EJC deposited downstream of a terminal intron, a PTC within it escapes NMD. Thus, bypassing NMD by *STAT2^RI23^* produces a truncated STAT2 variant that lacks part of its C-terminal TAD region. STAT2’s TAD is known to recruit essential co-factors that enable ISG induction by ISGF3 complex. Of those, physical interactions with the histone acetyltransferases P300 and GCN5 are of particular relevance, as they are thought to loosen the chromatin environment at ISG loci and enable ISG induction (*24*, *31*, *32*, *25*). Given previous observations that the STAT2 TAD does not contribute to ISGF3 complex assembly and DNA binding (*23*), our results suggest that even at modest expression levels, STAT2^RI23^ could sabotage ISG induction by competing with full-length STAT2 for ISGF3 formation. It is still unknown whether an intact TAD is required for STAT2 dephosphorylation and dissociation from DNA. If so, this could stabilize the inactive STAT^RI23^-containing ISGF3 at ISG loci and further amplify its dominant negative function. Thus, future investigations into the molecular basis of STAT2 TAD engagement with the transcriptional machinery could provide valuable insights into its role in immune response.

Our identification of UBA7 as an antiviral component downstream of SRRM2 fits a widely accepted view of ISGylation as an inhibitor of diverse viruses (*33*, *34*). This role of ISGylation can stem from at least two independent mechanisms. First, ISG15 conjugation to KSHV proteins can inhibit their activity, similar to what is known for influenza A NS1, SARS-CoV-2 N, and human cytomegalovirus UL26 proteins (*35–39*). Second, ISGylation of host innate immunity proteins enhances their antiviral activity, a process often targeted by viruses, including KSHV (*38*, *40–44*). We find that UBA7 suppresses the increase in KSHV genome replication caused by SRRM2 degradation and, even more potently, blunts KSHV infectious virion output. Interestingly, a recent study reported that ISGylation of herpesvirus capsid proteins, including KSHV ORF25, is dynamic – ISGylation helps virion assembly but is removed before viral egress (*45*). Thus, excessive ISGylation may perturb these dynamics, leading to decreased virion output.

More broadly, our study underscores the need to investigate the temporal dynamics of host-pathogen interactions. Viruses replicate with different kinetics, and their replication cycles are usually subdivided into phases. A given host or viral protein may play distinct roles at different phases of the viral lifecycle. Teasing apart these interactions mechanistically requires tools that allow manipulating both host and viral components with temporal precision. Our use of the degron system highlights the utility of one such tool in uncovering a previously unknown function of SRRM2 in regulating host innate immunity.

Future work on how nuclear speckles are dynamically altered during pathogenic stress, and how viruses interface with them at different stages of infection should provide mechanistic and possibly therapeutic insights into their gene regulatory functions.

## MATERIALS AND METHODS

### Cell culture, reactivation, and transfection

All cells were maintained at 37°C in a humidified incubator with 5% CO₂. iSLK.BAC16 cells were cultured in Dulbecco’s Modified Eagles Medium (Thermo Fisher, Cat. 11965-118) supplemented with 10% fetal bovine serum (FBS, Peak Serum), hygromycin B (1mg/ml; Gibco, Cat. 10687010), and puromycin (1µg/ml; Thermo Fisher, Cat. A1113803). BCBL-1 TREx-RTA BCBL-1 cells were maintained in RPMI1640 media (Gibco) supplemented with Tet-free FBS (via University of California, Berkeley Cell Culture Facility). Lytic reactivation was induced at ∼75-90% confluency with 5µg/ml doxycycline (Sigma, Cat. D9891-5G) and 1mM sodium butyrate (Sigma, Cat. B5887-5G) in iSLK.BAC16 cells, or doxycycline alone in BCBL-1 cells.

HEK293T cells were maintained in DMEM + 10% FBS and were used for both expression plasmid and lentiviral plasmid transfections via Lipofectamine 3000 (Thermo Fisher, L3000015) according to manufacturer’s instructions.

### Generation of iSLK.BAC16 SRRM2-dTAG line

An iSLK.BAC16 knock-in cell line with endogenous SRRM2 fused to dTAG was generated via CRISPR-Cas9-mediated homology-directed repair. The donor plasmid containing the dTAG and antibiotic selection cassette targeting the C-terminus of SRRM2 was a generous gift from Brian Liau’s lab and was previously described (*46*). The sgRNA targeting the 3’ end of SRRM2 coding sequence (5’-CCATGAGACACCGCTCCTCC-3’) was purchased from IDT. Recombinant *S. pyogenes* Cas9 nuclease was purchased from IDT.

Cas9 RNP complex was pre-assembled by incubating Cas9 nuclease (1µL, 62 µM) with sgRNA (1.5µL, 44µM) in 0.5 µL of Neon nucleofection Buffer R (Neon system, Thermo Fisher Scientific) for 15 min at room temperature. 3 x 10^6^ iSLK.BAC16 cells were resuspended in Buffer R (110 µL), mixed with preassembled Cas9 RNP (3µL) and donor plasmid (2 µg), and the mixture was nucleofected using the following parameters: 1100 V, 40 ms, 1 pulse. Cells were recovered in complete DMEM for 24h under standard culture conditions and then selected with blasticidin (10 µg/mL) for 5 days. Surviving cells were expanded and single-cell-sorted into a 96-well plate. Individual clones were expanded for 2–3 weeks and screened by genomic PCR (see Table S1 for primers) and nanopore sequencing (Plasmidsaurus) to confirm homozygous knock-ins. The following primers, which bind outside the homology arms used in the donor template, were used for screening: (F) 5’-CTCCACGCCATTCTCTTCCA, (R) 5’-AAGTGGCTGCCCCCTTAAC-3’.

### Generation of iSLK.BAC16 SRRM2-dTAG line with stable UBA7 expression

*UBA7* was amplified from iSLK.BAC16 cDNA and subcloned into a lentiviral vector with FLAG-P2A-BleoR fusion cassette at the C-terminus. The resultant vector was co-transfected with third-generation packaging plasmid mix consisting of pMDLg/pRRE, pRSV-REV, and pMD2.G (5 µg total DNA, 1:1:1 ratio) into HKE293T cells. Two days post-transfection, the supernatants containing lentiviral particles were transferred to iSLK.BAC16 SRRM2-dTAG line. Two days after infection, cells were selected in complete DMEM supplemented with 1 mg/ml zeocin for 10 days.

### dTAG-mediated degradation experiments

With the exception of time-point experiments, SRRM2 was degraded 3h prior to KSHV reactivation. iSLK.BAC16 SRRM2-dTAG cells were seeded in 6-well plates at a density of 4 x 10^5^ cells/well. The next day, DMSO or 1µM dTAG^V^-1 was added to designated wells, and cells were incubated for 3h before reactivation. For standard supernatant transfer assays (Fig. 2B), cells were reactivated for 72h to allow for full lytic cycle completion. For matched supernatant assay/viral genome qPCR experiments (Figs. 2G & H, Figs. 5D & E) cells were reactivated for 48h.

For time point experiments, unsigned time stamps (i.e. 12h, 24h, or 48h) indicate the duration of SRRM2 degradation after KSHV reactivation, where dTAG ligand was added 3h before reactivation (so total degradation time is time stamp + 3h). In contrast, signed time stamps (−3h, +6h, or +24h) indicate the time when dTAG was added with respect to reactivation. For all time point experiments, cells were harvested 48h post-reactivation.

### Interferon treatment

4×10^5^ of iSLK.BAC16 SRRM2-dTAG cells were seeded overnight in a 6-well plate. The next day, cells were treated with DMSO or dTAG ligand for 3h and induced with IFNα (R&D Systems, Cat. 10984-IF-010) for 12h. Cells were then lysed in TRIzol for RNA extraction or in RIPA lysis buffer for western blotting.

### siRNA knockdowns of SRRM2

Silencer select siRNA against SRRM2 (Thermo Fisher, s24004) or control (Thermo Fisher, Cat. 4390843) was used to deplete SRRM2 in iSLK.BAC16 and BCBL-1 cells (previously validated in (*4*)). Knockdown experiments in iSLK.BAC16 cells were performed via reverse transfection using Lipofectamine 2000 RNAiMAX according to manufacturer’s instructions, using 30pmol siRNA/5×10^5^ cells. Delivery of siRNA to BCBL-1 cells was performed via nucleofection using Neon transfection system using the following settings: single pulse at 1350V, 40ms pulse length, with 150pmol siRNA directly added to cells resuspended in Buffer T before electroporation. For both cell types, cells were recovered for 6h under standard culture conditions and reactivated with doxycycline and sodium butyrate (iSLK) or only doxycycline (BCBL-1) as described above.

### Processing cells for EdU-click and immunofluorescence analysis

For immunofluorescence imaging of SRRM2, 50,000 cells/well were seeded in an 8-well glass bottom dish (Cellvis, Cat. C8-1.5H-N). The next day, DMSO or dTAG ligand was added to designated wells for 3h. Cells were then reactivated in the presence of dTAG ligand for 12h, 24h, or 48h. Where indicated, cells were pulsed with 2mM 5-ethynyl-2’-deoxyridine (EdU, Thermo Fisher, Cat. A10044) for 1h to label viral replication compartments. Cells were rinsed twice with PBS and fixed in 4% paraformaldehyde for 20 min. After fixation, cells were rinsed twice with PBS and permeabilized with PBX + 0.5% Triton X-100 for 20 min.

After permeabilization cells were rinsed once with TBS (pH 8.0), and a click reaction mixture containing 2mM CuSO4, 0.1M sodium ascorbate, and 2µM Cy5-azide (Lumiprobe, Cat. A3330) in TBS was added to each well, 200µl/well. Samples were incubated for 30min at room temperature in the dark. Click reaction mixture was removed, and cells were rinsed 5x with permeabilization buffer.

Immunostaining of SRRM2 was performed after click reaction. Cells were first incubated in blocking solution (PBS + 0.5% Triton X-100 + 0.5% Bovine Serum Albumin) for 30min. Blocking solution was then removed and primary antibody against SRRM2 (Cell Signaling, Cat. 19700S), diluted at 1:1000 in blocking solution, was added to each well at 100µl/well. The plate was parafilm-covered and cells were stained at 4℃ overnight with gentle rocking. The next day, primary antibody solution was removed, and cells were rinsed 3x with PBS and washed with blocking buffer for 30 min. Secondary antibody (Alexa Fluor 546, Thermo Fisher, Cat. A11035) was diluted in blocking buffer at 1:1000 together with Hoechst stain and added to each well at 100 µl/well. Samples were stained for 2h at room temperature. Samples were then rinsed with PBS and washed with blocking solution as before. Samples were imaged immediately or stored at 4℃ in PBS overnight, covered in aluminum foil, before imaging.

### Confocal microscopy and image analysis

All images were acquired on the Nikon Ti2 spinning disc confocal microscope with the CSU-W1 SoRa scanner using a 40X water immersion objective combined with 2.8x internal magnification changer.

SRRM2 nuclear speckles were quantified from 3D fluorescence image stacks acquired across unreactivated, 12 h, 24 h, and 48 h reactivation timepoints. SRRM2 and Hoechst channels were extracted from raw image stacks. Pixel classification was performed in ilastik (*47*) using manually trained models for Hoechst and SRRM2, and the target probability channel was exported for downstream analysis. Nuclei were segmented from the Hoechst probability maps by thresholding at 0.5, removing small objects, computing an anisotropy-corrected 3D Euclidean distance transform, and applying marker-controlled watershed using an h-maxima value of 12. For each individual speckle, mean SRRM2 intensity and 3D volume were measured. To quantify speckle morphology, the XY plane containing the largest cross-sectional area of each speckle was identified, and speckle features, including eccentricity and shape, of that section were calculated.

For 3D analysis of speckle-vRC distances, 3D stacks of unreactivated or reactivated (48h) cells were individually cropped to focus analysis only cells containing viral replication compartments. Hoechst (nuclear label), SRRM2 (speckles), and EdU (vRCs) channels were segmented via manually trained ilastik models to generate probability maps. Individual nuclei were separated using a three-dimensional watershed algorithm with Gaussian smoothing (σ = 0.75 µm), h-maxima seed detection (h = 0.75 µm), and a minimum seed separation of 1.25 µm. SRRM2 and EdU were segmented with the probability threshold of 0.75. To generate vRC envelope mask, 3D morphological closing was applied to the EdU segmentation with a maximum gap setting of **1 µm**, corresponding to a closing radius of 0.5 µm. For each segmented nuclear speckle, the geometric centroid was calculated, and its signed Euclidean distance to the nearest vRC boundary was estimated using three-dimensional distance transforms with anisotropic voxel spacing (0.058 µm in XY and 0.3 µm in Z). Negative and positive distances indicated centroids located inside and outside the EdU-positive regions, respectively.

To determine whether nuclear speckles exhibited nonrandom spatial positioning relative to vRCs, two spatial randomization models were implemented. In the unrestricted model, nuclear speckles were randomly repositioned throughout the nuclear volume, allowing overlap with vRCs. In the restricted model, speckles were repositioned exclusively within the nuclear volume outside the corresponding EdU mask.

Individual speckles were translated as intact three-dimensional objects, preserving their original morphology, volume, and orientation. Both models required speckles to remain entirely within the nuclear boundary and prohibited overlap between simulated speckles. 25 independent random arrangements were generated per nucleus.

### RNA extraction and sequencing

For RNAseq experiments, 4×10^5^ of iSLK.BAC16 SRRM2-dTAG cells were seeded into 6-well plates. Next day, DMSO or dTAG^V^-1 was added for 3h before reactivation for 12, 24, or 48h. Total RNA was extracted using TRIzol (Thermo Fisher, Ca. 15596018), followed by double phenol:chloroform extraction with TURBO DNase digest between each extraction. Total RNA was precipitated with isopropanol, followed by 75% ethanol wash. RNA concentration was measured using Qubit RNA Broad Range reagent (Thermo Fisher, Cat. Q10211) and RNA quality was analyzed on TapeStation using High Sensitivity RNA ScreenTape (Agilent, Cat. 5067-5579) according to the manufacturer’s instructions.

For library preparation, a total of 500ng of starting RNA was used for each condition, spiked with ERCC spike-in mix (Thermo Fisher, Cat. 4456740) according to manufacturer’s recommendation. Libraries were prepared using KAPA RNA Hyperprep Kit with RiboErase (Roche) following the manufacturer’s protocol. Library quality was analyzed via TapeStation with High Sensitivity D1000 ScreenTape (Agilent). Libraries were quantified by qPCR, pooled by molarity and sequenced on Illumina NovaSeq X 10B with 150 bp paired-end reads.

### RNAseq analysis, infection context

Raw paired-end reads were processed using HTStream (v1.3.0), with quality and length filtering; removal of contaminant and ribosomal RNA reads; and trimming of adapters, poly(A/T) tails, and ambiguous nucleotides. Genome indexing was done with STAR (v2.7.11b) (*48*) using the human GRCh38.p14 genome assembly (ensembl.org) and GENCODE v49 annotations. Human, KSHV BAC.16, and ERCC spike-in references were concatenated for the analysis. Reads were aligned with STAR and count tables were generated using featureCounts.

Differential gene expression analysis was conducted in RStudio using edgeR and limma with voom transformation. RNA-seq read counts for host and viral genes were filtered to remove lowly expressed genes prior to normalization using the filterByExpr() R function. For each pairwise comparison, library size was calculated as the total read count across all different feature categories combined per sample, and a composition normalization factor was computed via TMM applied to the ERCC spike-in probes, then applied uniformly to the host or viral gene subset being analyzed. Differentially expressed genes were visualized as volcano plots generated in R using the ggplot2 package. NCBI GEO accession numbers are pending for the RNAseq.

### RNAseq analysis, IFN stimulation (via Plasmidsaurus)

Quality of the fastq files was assessed using FastQC v0.12.1. Reads were then quality filtered using fastp v0.24.0 with poly-X tail trimming, 3’ quality-based tail trimming, a minimum Phred quality score of 15, and a minimum length requirement of 50 bp. Quality-filtered reads were aligned to the reference genome using STAR aligner v2.7.11 with non-canonical splice junction removal and output of unmapped reads, followed by coordinate sorting using samtools v1.22.1. PCR and optical duplicates were removed using UMI-based deduplication with UMIcollapse v1.1.0. Alignment quality metrics, strand specificity, and read distribution across genomic features were assessed using RSeQC v5.0.4 and Qualimap v2.3, with results aggregated into a comprehensive quality control report using MultiQC v1.32. Gene-level expression quantification was performed using featureCounts (subread package v2.1.1) with strand-specific counting, multi-mapping read fractional assignment, exons and three prime UTR as the feature identifiers, and grouped by gene_id. Final gene counts were annotated with gene biotype and other metadata extracted from the reference GTF file. Differential expression was done with edgeR v4.0.16 using standard practice including filtering for low-expressed genes with edgeR::filterByExprwith default values.

### Splicing analysis using rMATS

Alternative splicing was quantified using rMATS (v4.3.0). For each timepoint, BAM files were supplied to rMATS along with the GENCODE GRCh38 GTF annotation (-t paired, --readLength 150). In each comparison, DMSO-treated samples were designated group b1 and dTAG-treated samples group b2, and rMATS’s reported Percent Spliced In (PSI, “IncLevel”) changes were calculated as (ΔPSI) = PSI(DMSO) − PSI(dTAG). Thus, negative ΔPSI indicates a splicing change induced by dTAG-mediated SRRM2 degradation. rMATS was run in its default (annotation-based, non-*de novo*) mode, quantifying five alternative splicing event classes (skipped exon, alternative 5′/3′ splice site, mutually exclusive exons, and retained intron). For retained intron events specifically, PSI represents the fraction of reads consistent with retention of the intron, and quantification used the JCEC (junction counts plus reads mapping within the retained intron body). Significance threshold for splicing events was set at FDR < 0.05 and |ΔPSI| ≥ 0.1.

### Quantification of relative infectious virion production via supernatant transfer

To quantify relative KSHV infectious virion production, 4 x 10^5^ cells/well were seeded in 6-well plates. For dTAG experiments, the dTAG ligand was added at time points indicated in each experiment. Cells were reactivated for 72h or, when simultaneously measuring viral genomic DNA, for 48h. Supernatants were collected in 1.5ml tubes, centrifuged at maximum speed at 4°C to precipitate cell debris and filtered through a 0.45µm filter. Filtered supernatants, 150µl per sample, were then mixed with freshly trypsinized HEK293T cells (6×10^5^/well, suspended in 850µl of DMEM in 12-well plates, total 1ml per well) and the plates were centrifuged at 1000 x *g* for 30 min. Cells were incubated under standard culture conditions. The next day, cells were thoroughly trypsinized to a single-cell state and fixed with 4% paraformaldehyde for 15 min. The fixed cells were then filtered into FACS tubes with cell strainer caps (Corning, Cat. 352235), and GFP+ cells were quantified on a BD Accuri C6 Plus Flow Cytometer (in the lab) or a BD LSRFortessa at UC Berkeley’s Flow Cytometry Facility.

### Quantification of viral genomic DNA by qPCR

To quantify changes in KSHV genome copy number, 4×10^5^ cells/well were seeded in 6-well plates. The next day, DMSO or dTAG ligand were added for 3h and cells were then reactivated for 48h. Cells were scraped and collected in 1.5ml tubes, rinsed with PBS, and genomic DNA was extracted using QIAmp DNA Blood Mini Kit (QIAGEN, 51104) following the protocol provided in the kit. The concentration of purified DNA was measured by nanodrop and 20ng of total DNA was used for qPCR using primers recognizing promoter sequences of *ActB* (host control) and *Orf57* (KSHV). Data was first normalized to ActB amplification and then to control condition to obtain fold change values.

### RT-qPCR

Total RNA was extracted with TRIzol from samples reactivated for 48h as described above. A total of 1µg of purified RNA was reverse transcribed using SuperScript IV (Thermo Fisher, Cat. 18090050) and random 9-mer oligos according to manufacturer’s instructions. The cDNA was diluted 5X and 2µl of template was combined with 10µl of PowerUp™ SYBR™ Green Master Mix (Thermo Fisher, Cat. A25778) containing primers specified in Table S1. For gene expression analysis, relative transcript abundance was first normalized to 18S, following normalization to control conditions to obtain fold change values.

### 4sU labeling and purification

For 4sU experiments, 2 x 10^6^ iSLK.BAC16 SRRM2-dTAG cells were seeded in 10cm plates. The next day, DMSO or dTAG ligand was added to each plate for 3h. Cells were then reactivated for 48h. Before harvest, cells were pulsed with 500 µM 4-thiouridine (4sU; Sigma-Aldrich, Cat. T4509-100MG) for 30 min. Cells were lysed in TRIzol and total RNA was extracted as described above. A total of 50 µg RNA was biotinylated in biotinylation buffer (10 mM Tris [pH 7.4], 1 mM EDTA) using 200 µg HPDP-biotin (Pierce^TM^ EZ-link® HPDP-biotin; VWR, Cat. PI21341). The reaction was incubated with constant rotation at room temperature for 2h in the dark. Biotinylated RNA was isolated by phenol:chloroform extraction and precipitated with isopropanol. The RNA pellet was resuspended in nuclease-free water. 50 µl Dynabeads MyOne streptavidin C1 (Thermo Fisher, Cat. 65001) were pre-washed twice with 1X wash buffer (100 mM Tris [pH 7.5], 10 mM EDTA, 1 M NaCl, 0.1% Tween 20) and labeled RNA was added to the beads. Samples were incubated for 1h at RT in the dark with constant rotation. Samples were then washed 3X with 65°C wash buffer and 3X with RT wash buffer. Biotinylated RNA was eluted from the beads using 100 mM DTT and precipitated with 100% ethanol. Purified nascent RNA concentration was measured by Qubit RNA High Sensitivity reagent and subjected to RT-qPCR with STAT2 primers (Table S1).

### Western blotting

Whole-cell lysates were prepared in RIPA buffer (50 mM Tris-HCl pH 7.5, 150 mM NaCl, 2 mM EDTA, 1% Nonidet P-40, 1% SDS) supplemented with protease inhibitor cocktail (Roche). Lysates were clarified by centrifugation and protein concentrations were determined using a Pierce Ionic Detergent Compatibility Reagent (Thermo Fisher, Cat. 22663) dissolved in Pierce 660nm Assay Reagent (Thermo Fisher, Cat. 22660) according to manufacturer’s instructions. Equivalent protein amounts (30-50 µg) were resolved on a 4-15% gradient gel (Bio-Rad, Cat. 456-1084), transferred to PVDF membranes, and blotted with the following antibodies: STAT2 (Cell Signaling, Cat. 72604S), UBE1L/UBA7 (Proteintech, Cat. 15818-1-AP), ISG15 (Proteintech, Cat. 15981-1-AP), and GAPDH (Cell Signaling, Cat. 2118) using concentrations recommended by the manufacturer.

### Dual-luciferase Assay

4 x 10^5^ HEK293T cells were seeded in a 12-well plate. The next day, cells were transfected with 5 ng of ISG56 (IFIT1)-Fluc reporter, 1 ng of HSVTK-Rluc reporter, and 50 ng of pCDNA3-HA-IRF9, pCDNA3-HA-STAT1, and pCDNA-HA-STAT2 or STAT2^RI23^ via Lipofectamine 3000 transfection reagent according to manufacturer’s recommendations. Empty vector was supplemented where necessary to ensure that all transfection conditions used equal amounts of total DNA. Cells were incubated in standard culture conditions for 24h. The next day, cells were stimulated with 1ng/ml IFNα for 12h. The media was then aspirated, cells were rinsed once with PBS, scraped into 1.5ml tubes, and pelleted by short centrifugation at maximum speed. Dual luciferase assay was performed using Promega Dual Luciferase Assay kit (Promega, Cat. E1910) with several modifications to the manufacturer’s protocol. Briefly, after pelleting cells were lysed in 50 µl of Passive Lysis Buffer and centrifuged at maximum speed for 20 min to clear the lysates.

Reporter measurements were carried out on a TECAN Spark® multimode microplate reader in a 96-well plate with 5 µl of lysate and 50 µl of LARII (injected first) and Stop&Glo (injected second) substrates to acquire Fluc and Rluc measurements, respectively. The experiments were done in biological triplicates, with each replicate measured in technical duplicate. The Fluc reporter measurements were normalized to Rluc values, and all conditions were normalized to control to obtain fold change values.

### Statistical analysis

Unless stated otherwise, all data was quantified from at least 3 biological replicates. Statistical significance was determined by unpaired two-tailed Student’s t-test or one-way ANOVA, with p-value indicated as follows: *\*p < 0.05; **p < 0.01; ***p < 0.001; ****p<0.0001.* Except for RNAseq data, (which was analyzed in python) all statistical analysis presented throughout the study was done in Prism (GraphPad).

## ACKNOWLEDGEMENTS

We thank the Glaunsinger lab members for helpful discussion. We thank Brian Liau for the SRRM2-dTAG donor plasmid. We also thank Melaine Delcroix and the UC Berkeley Flow Cytometry Core Facility for help with the flow cytometer.

## AUTHOR CONTRIBUTIONS

**S.A.T. and B.A.G:** Conceptualization (lead); Investigation (lead); Writing – original draft (lead).

**R.S.:** Investigation (supporting); Writing – original draft (supporting).

**D.J.:** Investigation (supporting); Writing – original draft (supporting).

## REFERENCES

1. R. L. Philips, Y. Wang, H. Cheon, Y. Kanno, M. Gadina, V. Sartorelli, C. M. Horvath, J. E. Darnell, G. R. Stark, J. J. O’Shea, The JAK-STAT pathway at 30: Much learned, much more to do. Cell 185, 3857–3876 (2022).

2. J. W. Schoggins, Interferon-Stimulated Genes: What Do They All Do? Annu. Rev. Virol. 6, 567–584 (2019).

3. M. T. Ueda, J. Inamo, F. Miya, M. Shimada, K. Yamaguchi, Y. Kochi, Functional and dynamic profiling of transcript isoforms reveals essential roles of alternative splicing in interferon response. Cell Genomics 4, 100654 (2024).

4. İ. A. Ilik, M. Malszycki, A. K. Lübke, C. Schade, D. Meierhofer, T. Aktaş, SON and SRRM2 are essential for nuclear speckle formation. eLife 9, e60579 (2020).

5. S. Xu, S.-K. Lai, D. Y. Sim, W. S. L. Ang, H. Y. Li, X. Roca, SRRM2 organizes splicing condensates to regulate alternative splicing. Nucleic Acids Research 50, 8599–8614 (2022).

6. M. Zhang, Z. Gu, S. Guo, Y. Sun, S. Ma, S. Yang, J. Guo, C. Fang, L. Shu, Y. Ge, Z. Chen, B. Wang, SRRM2 phase separation drives assembly of nuclear speckle subcompartments. Cell Reports 43, 113827 (2024).

7. M. Małszycki, L. Martina, İ. A. Ilık, D. Salgado Figueroa, N. Dasgupta, M. F. Çoşar, K.-T. Kim, G. Carraco, B. Fauler, D. Meierhofer, T. Mielke, H. Imai, C. Alev, F. Ay, T. Aktaş, Nuclear speckles enable processing of RNA from GC-rich isochores. Cell, S009286742600098X (2026).

8. A. Mor, A. White, K. Zhang, M. Thompson, M. Esparza, R. Muñoz-Moreno, K. Koide, K. W. Lynch, A. García-Sastre, B. M. A. Fontoura, Influenza virus mRNA trafficking through host nuclear speckles. Nat Microbiol 1, 16069 (2016).

9. A. C. Francis, M. Marin, P. K. Singh, V. Achuthan, M. J. Prellberg, K. Palermino-Rowland, S. Lan, P. R. Tedbury, S. G. Sarafianos, A. N. Engelman, G. B. Melikyan, HIV-1 replication complexes accumulate in nuclear speckles and integrate into speckle-associated genomic domains. Nat Commun 11, 3505 (2020).

10. M. Kleer, R. P. Mulloy, M. P. Bui-Marinos, M. J. Johnston, M. F. Khan, D. C. Schriemer, J. A. Corcoran, Nuclear body assembly by a viral repeat RNA promotes Kaposi’s sarcoma-associated herpesvirus gene expression. Molecular Cell, S1097276526005915 (2026).

11. S. Nadav-Eliyahu, C. Bohrer, A. Boocholez, N. Kinor, V. Aho, J. I. C. Benichou, S. Mattola, S. Salminen, H. Niskanen, M. U. Kaikkonen, M. Vihinen-Ranta, Y. Shav-Tal, Nuclear speckles are regulatory hubs for viral and host mRNA expression during HSV-1 infection. Proc. Natl. Acad. Sci. U.S.A. 123, e2511555123 (2026).

12. E. Alkalay, C. Gam Ze Letova Refael, I. Shoval, N. Kinor, R. Sarid, Y. Shav-Tal, The Sub-Nuclear Localization of RNA-Binding Proteins in KSHV-Infected Cells. Cells 9, 1958 (2020).

13. F. Y. Wu, S. E. Wang, Q.-Q. Tang, M. Fujimuro, C.-J. Chiou, Q. Zheng, H. Chen, S. D. Hayward, M. D. Lane, G. S. Hayward, Cell Cycle Arrest by Kaposi’s Sarcoma-Associated Herpesvirus Replication-Associated Protein Is Mediated at both the Transcriptional and Posttranslational Levels by Binding to CCAAT/Enhancer-Binding Protein α and p21 ^CIP-1^. J Virol 77, 8893–8914 (2003).

14. Y. Izumiya, K. Kobayashi, K. Y. Kim, M. Pochampalli, C. Izumiya, B. Shevchenko, D.-H. Wang, S. B. Huerta, A. Martinez, M. Campbell, H.-J. Kung, Kaposi’s Sarcoma-Associated Herpesvirus K-Rta Exhibits SUMO-Targeting Ubiquitin Ligase (STUbL) Like Activity and Is Essential for Viral Reactivation. PLoS Pathog 9, e1003506 (2013).

15. R. Strahan, P. Dabral, K. Dingman, C. Stadler, K. Hiura, S. C. Verma, Kaposi’s Sarcoma-Associated Herpesvirus Deregulates Host Cellular Replication during Lytic Reactivation by Disrupting the MCM Complex through ORF59. J Virol 92, e00739–18 (2018).

16. B. Nabet, J. M. Roberts, D. L. Buckley, J. Paulk, S. Dastjerdi, A. Yang, A. L. Leggett, M. A. Erb, M. A. Lawlor, A. Souza, T. G. Scott, S. Vittori, J. A. Perry, J. Qi, G. E. Winter, K.-K. Wong, N. S. Gray, J. E. Bradner, The dTAG system for immediate and target-specific protein degradation. Nat Chem Biol 14, 431–441 (2018).

17. B. Nabet, F. M. Ferguson, B. K. A. Seong, M. Kuljanin, A. L. Leggett, M. L. Mohardt, A. Robichaud, A. S. Conway, D. L. Buckley, J. D. Mancias, J. E. Bradner, K. Stegmaier, N. S. Gray, Rapid and direct control of target protein levels with VHL-recruiting dTAG molecules. Nat Commun 11, 4687 (2020).

18. J. Myoung, D. Ganem, Generation of a doxycycline-inducible KSHV producer cell line of endothelial origin: Maintenance of tight latency with efficient reactivation upon induction. Journal of Virological Methods 174, 12–21 (2011).

19. K. F. Brulois, H. Chang, A. S.-Y. Lee, A. Ensser, L.-Y. Wong, Z. Toth, S. H. Lee, H.-R. Lee, J. Myoung, D. Ganem, T.- K. Oh, J. F. Kim, S.-J. Gao, J. U. Jung, Construction and Manipulation of a New Kaposi’s Sarcoma-Associated Herpesvirus Bacterial Artificial Chromosome Clone. J Virol 86, 9708–9720 (2012).

20. H. Nakamura, M. Lu, Y. Gwack, J. Souvlis, S. L. Zeichner, J. U. Jung, Global Changes in Kaposi’s Sarcoma-Associated Virus Gene Expression Patterns following Expression of a Tetracycline-Inducible Rta Transactivator. J Virol 77, 4205–4220 (2003).

21. S. Shen, J. W. Park, Z. Lu, L. Lin, M. D. Henry, Y. N. Wu, Q. Zhou, Y. Xing, rMATS: Robust and flexible detection of differential alternative splicing from replicate RNA-Seq data. Proc. Natl. Acad. Sci. U.S.A. 111 (2014).

22. M. C. Dyle, D. Kolakada, M. A. Cortazar, S. Jagannathan, How to get away with nonsense: Mechanisms and consequences of escape from nonsense-mediated RNA decay. WIREs RNA 11, e1560 (2020).

23. S. A. Qureshi, S. Leung, I. M. Kerr, G. R. Stark, J. E. Darnell, Function of Stat2 Protein in Transcriptional Activation by Alpha Interferon. Mol Cell Biol 16, 288–293 (1996).

24. S. Bhattacharya, R. Eckner, S. Grossman, E. Oldread, Z. Arany, A. D’Andrea, D. M. Livingston, Cooperation of Stat2 and p300/CBP in signalling induced by interferon-a. 383 (1996).

25. J. M. Wojciak, M. A. Martinez-Yamout, H. J. Dyson, P. E. Wright, Structural basis for recruitment of CBP/p300 coactivators by STAT1 and STAT2 transactivation domains. EMBO J 28, 948–958 (2009).

26. Y.-C. Perng, D. J. Lenschow, ISG15 in antiviral immunity and beyond. Nat Rev Microbiol 16, 423–439 (2018).

27. L. Frankiw, D. Majumdar, C. Burns, L. Vlach, A. Moradian, M. J. Sweredoski, D. Baltimore, BUD13 Promotes a Type I Interferon Response by Countering Intron Retention in Irf7. Molecular Cell 73, 803–814.e6 (2019).

28. A. Panthi, M. B. Ferretti, O. Howard, S. M. Pokharel, R. McCracken, S. Boudreault, M. Quesnel-Vallieres, Q. Li, S. Cherry, K. W. Lynch, Alternatively spliced isoforms of IRF7 differentially regulate interferon expression to tune response to viral infection. Cell Reports 44, 116166 (2025).

29. R. P. Englander, M. Brugiolo, M. Devoucoux, T.-C. Wu, M. Kostich, N. K. Leclair, I. Walawalkar, H. G. Kang, S. Park, F. Marches, M. E. Peeples, P. Chen, J. Banchereau, P. Yu, A. Salner, R. Banchereau, K. Palucka, O. Anczuków, Intron retention regulates STAT2 function and associates with immunotherapy response in lung cancer. Science 394, eaea7156 (2026).

30. S. Lykke-Andersen, T. H. Jensen, Nonsense-mediated mRNA decay: an intricate machinery that shapes transcriptomes. Nat Rev Mol Cell Biol 16, 665–677 (2015).

31. M. Paulson, S. Pisharody, L. Pan, D. E. Levy, S. Guadagno, A. L. Mui, Stat Protein Transactivation Domains Recruit p300/CBP through Widely Divergent Sequences. Journal of Biological Chemistry 274, 25343–25349 (1999).

32. M. Paulson, C. Press, E. Smith, N. Tanese, D. E. Levy, IFN-Stimulated transcription through a TBP-free acetyltransferase complex escapes viral shutoff. Nat Cell Biol 4, 140–147 (2002).

33. B. T. Freitas, F. E. M. Scholte, É. Bergeron, S. D. Pegan, How ISG15 combats viral infection. Virus Research 286, 198036 (2020).

34. I. Muhammad, K. Contes, M. T. Bility, Q. Tang, Chasing Virus Replication and Infection: PAMP-PRR Interaction Drives Type I Interferon Production, Which in Turn Activates ISG Expression and ISGylation. Viruses 17, 528 (2025).

35. Y. Tang, G. Zhong, L. Zhu, X. Liu, Y. Shan, H. Feng, Z. Bu, H. Chen, C. Wang, Herc5 Attenuates Influenza A Virus by Catalyzing ISGylation of Viral NS1 Protein. The Journal of Immunology 184, 5777–5790 (2010).

36. C. Zhao, T.-Y. Hsiang, R.-L. Kuo, R. M. Krug, ISG15 conjugation system targets the viral NS1 protein in influenza A virus–infected cells. Proc. Natl. Acad. Sci. U.S.A. 107, 2253–2258 (2010).

37. Y. J. Kim, E. T. Kim, Y.-E. Kim, M. K. Lee, K. M. Kwon, K. I. Kim, T. Stamminger, J.-H. Ahn, Consecutive Inhibition of ISG15 Expression and ISGylation by Cytomegalovirus Regulators. PLoS Pathog 12, e1005850 (2016).

38. W. Bang, J. Kim, K. Seo, J. Lee, J. H. Han, D. Park, J. H. Cho, D. Shin, K.-H. Kim, M. J. Song, J.-H. Ahn, Suppression of SARS-CoV-2 nucleocapsid protein dimerization by ISGylation and its counteraction by viral PLpro. Front. Microbiol. 15, 1490944 (2024).

39. J. Zhu, G. Liu, Z. Sayyad, C. M. Goins, S. R. Stauffer, M. U. Gack, ISGylation of the SARS-CoV-2 N protein by HERC5 impedes N oligomerization and thereby viral RNA synthesis. J Virol 98, e00869–24 (2024).

40. P. Przanowski, S. Loska, D. Cysewski, M. Dabrowski, B. Kaminska, ISG’ylation increases stability of numerous proteins including Stat1, which prevents premature termination of immune response in LPS-stimulated microglia. Neurochemistry International 112, 227–233 (2018).

41. G. Liu, J.-H. Lee, Z. M. Parker, D. Acharya, J. J. Chiang, M. Van Gent, W. Riedl, M. E. Davis-Gardner, E. Wies, C. Chiang, M. U. Gack, ISG15-dependent activation of the sensor MDA5 is antagonized by the SARS-CoV-2 papain-like protease to evade host innate immunity. Nat Microbiol 6, 467–478 (2021).

42. L. Chu, L. Qian, Y. Chen, S. Duan, M. Ding, W. Sun, W. Meng, J. Zhu, Q. Wang, H. Hao, C. Wang, S. Cui, HERC5-catalyzed ISGylation potentiates cGAS-mediated innate immunity. Cell Reports 43, 113870 (2024).

43. Y. Qin, M. Wang, X. Meng, M. Wang, H. Jiang, Y. Gao, J. Li, C. Zhao, C. Han, W. Zhao, X. Zheng, ISGylation by HERCs facilitates STING activation. Cell Reports 43, 114135 (2024).

44. S. R. Jacobs, C. M. Stopford, J. A. West, C. L. Bennett, L. Giffin, B. Damania, Kaposi’s Sarcoma-Associated Herpesvirus Viral Interferon Regulatory Factor 1 Interacts with a Member of the Interferon-Stimulated Gene 15 Pathway. J Virol 89, 11572–11583 (2015).

45. S. Li, S. Feng, Y. Liu, C. Qin, J. Zhang, T. Saito, X. Xie, W. Fu, R. Wang, Y. Zheng, Z. Shu, W. Yeh, S. Sasaki, N. Tjokro, L. Chen, J. Munger, W. Yuan, J. Jung, C. Chen, P. Feng, Herpesviruses hijack ISGylation to promote viral capsid assembly. Science Advances (2026).

46. DNA methylation insulates genic regions from CTCF loops near nuclear speckles. eLife 13, RP102930 (2025).

47. S. Berg, D. Kutra, T. Kroeger, C. N. Straehle, B. X. Kausler, C. Haubold, M. Schiegg, J. Ales, T. Beier, M. Rudy, K. Eren, J. I. Cervantes, B. Xu, F. Beuttenmueller, A. Wolny, C. Zhang, U. Koethe, F. A. Hamprecht, A. Kreshuk, ilastik: interactive machine learning for (bio)image analysis. Nat Methods 16, 1226–1232 (2019).

48. A. Dobin, C. A. Davis, F. Schlesinger, J. Drenkow, C. Zaleski, S. Jha, P. Batut, M. Chaisson, T. R. Gingeras, STAR: ultrafast universal RNA-seq aligner. Bioinformatics 29, 15–21 (2013).

