## Supplemental Figures (S1-S6) for "The nuclear speckle scaffold SRRM2 controls STAT2 splicing and innate immune gene expression during viral infection"

### Fig. S1

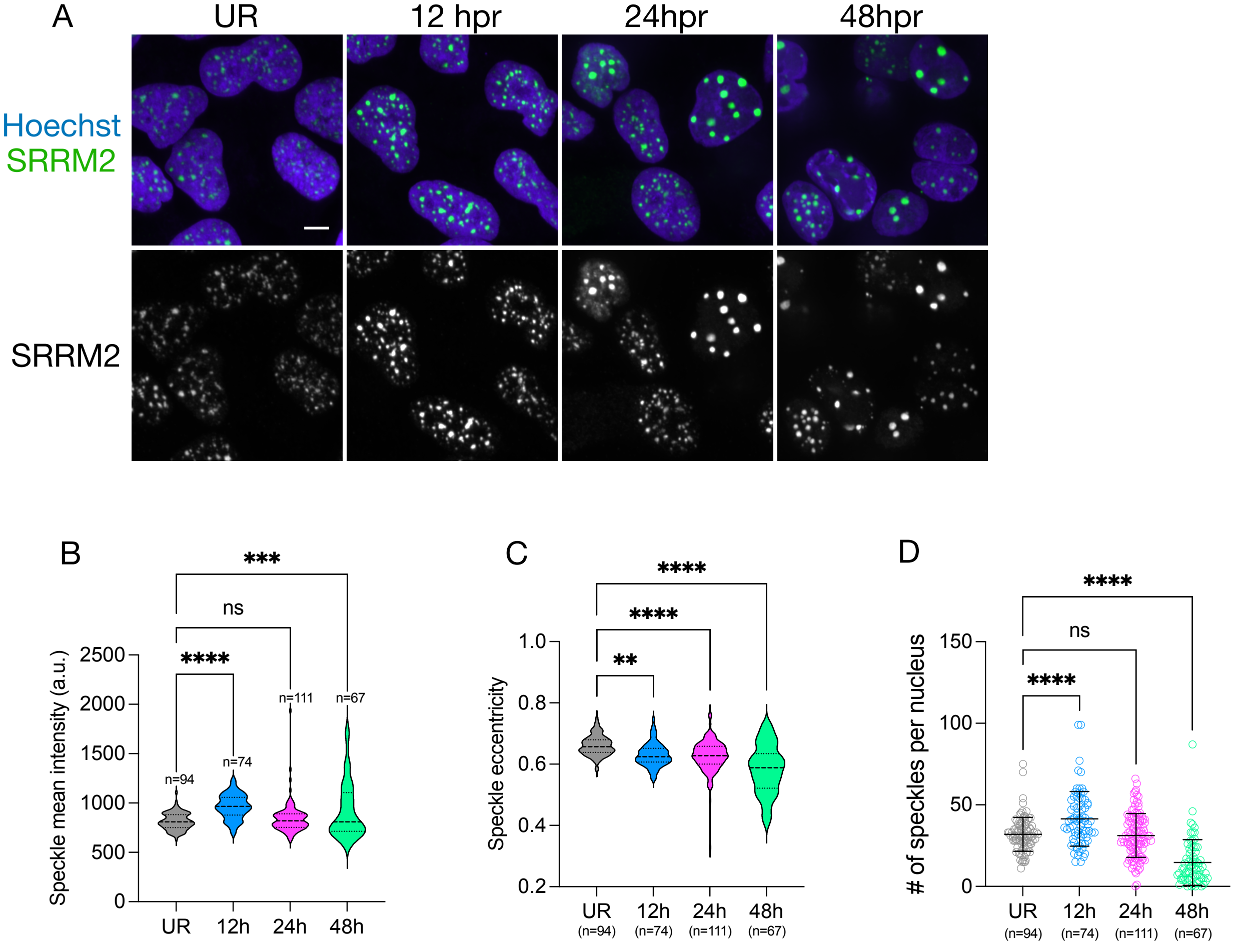

A
UR
12 hpr
24hpr
48hpr
Hoechst
SRRM2
SRRM2
B
Speckle mean intensity (a.u.)
2500
2000
1500
1000
500
0
***
ns
****
n=94
n=74
n=111
n=67
UR
12h
24h
48h
C
Speckle eccentricity
1.0
0.8
0.6
0.4
0.2
****
****
**
UR (n=94)
12h (n=74)
24h (n=111)
48h (n=67)
D
# of speckles per nucleus
150
100
50
0
****
ns
****
UR (n=94)
12h (n=74)
24h (n=111)
48h (n=67)

**Fig. S1: Lytic KSHV remodels SRRM2-enriched nuclear speckles.**

**(A)** Confocal images of iSLK.BAC16 cells immunostained with anti-SRRM2 antibodies at the indicated times post-reactivation (hpr) into the KSHV lytic cycle. **(B)** Quantification of SRRM2 intensity within speckles. **(C)** Quantification of speckle eccentricity (less eccentric = more circular). **(D)** Quantification of # of speckles per nucleus. For all plots, each point represents the mean per nucleus.

### Fig. S2

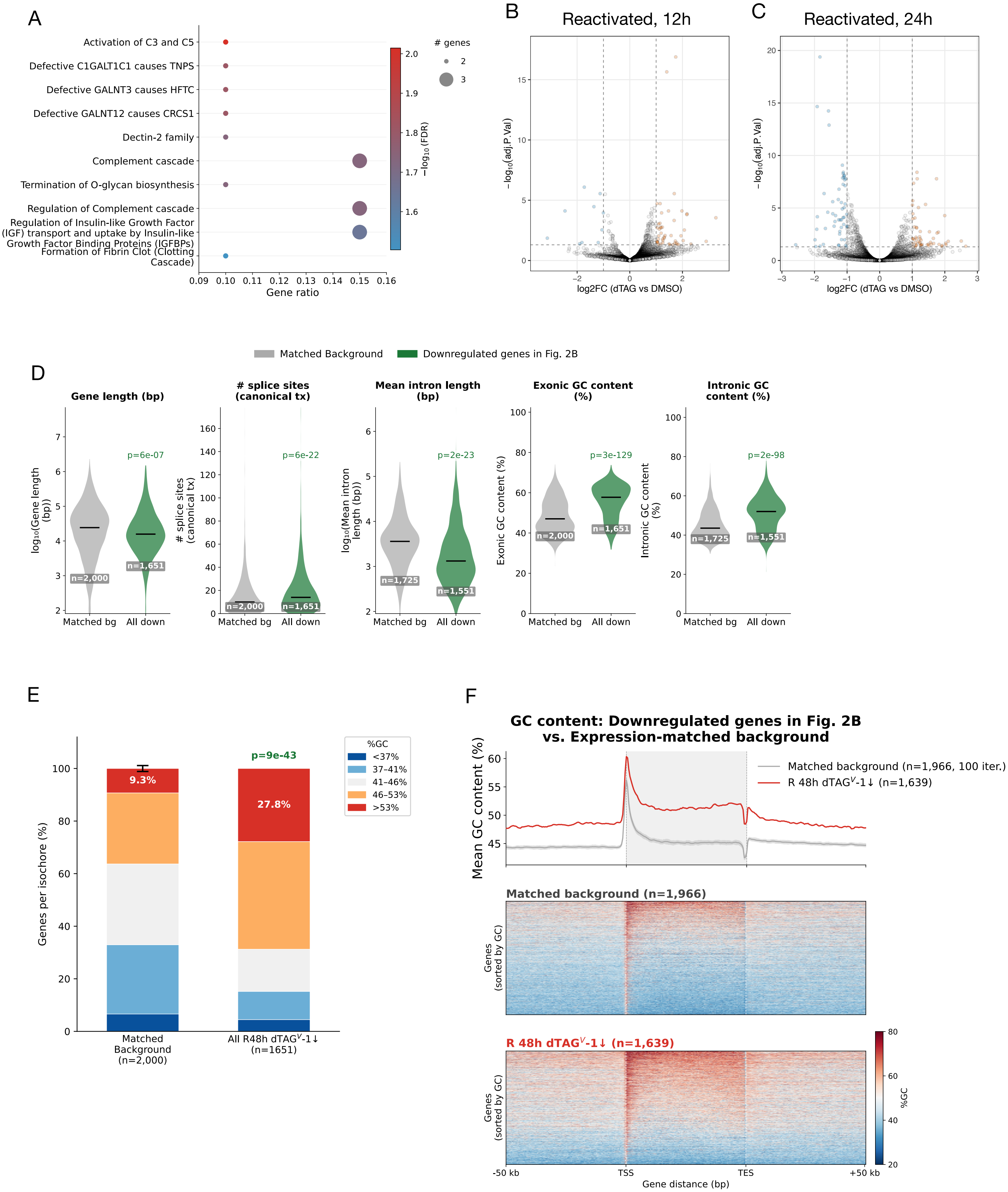


A
Activation of C3 and C5
Defective C1GALT1C1 causes TNPS
Defective GALNT3 causes HFTC
Defective GALNT12 causes CRCS1
Dectin-2 family
Complement cascade
Termination of O-glycan biosynthesis
Regulation of Complement cascade
Regulation of Insulin-like Growth Factor (IGF) transport and uptake by Insulin-like Growth Factor Binding Proteins (IGFBPs)
Formation of Fibrin Clot (Clotting Cascade)
0.09 0.10 0.11 0.12 0.13 0.14 0.15 0.16
Gene ratio
2.0 1.9 1.8 1.7 1.6
$-\log_{10}$(FDR)
### genes
2
3
B
Reactivated, 12h
$-\log_{10}$(adj.P.Val)
15 10 5 0
−2 0 2
log2FC (dTAG vs DMSO)
C
Reactivated, 24h
$-\log_{10}$(adj.P.Val)
20 15 10 5 0
−3 −2 −1 0 1 2 3
log2FC (dTAG vs DMSO)
D
Matched Background
Downregulated genes in Fig. 2B
Gene length (bp)
$\log_{10}$(Gene length (bp))
7 6 5 4 3 2
p=6e-07
n=2,000
n=1,651
Matched bg
All down
### splice sites (canonical tx)
### splice sites (canonical tx)
160 140 120 100 80 60 40 20 0
p=6e-22
n=2,000
n=1,651
Matched bg
All down
Mean intron length (bp)
$\log_{10}$(Mean intron length (bp))
6 5 4 3 2
p=2e-23
n=1,725
n=1,551
Matched bg
All down
Exonic GC content (%)
Exonic GC content (%)
100 80 60 40 20 0
p=3e-129
n=2,000
n=1,651
Matched bg
All down
Intronic GC content (%)
Intronic GC content (%)
100 80 60 40 20 0
p=2e-98
n=1,725
n=1,551
Matched bg
All down
E
Genes per isochore (%)
100 80 60 40 20 0
9.3%
p=9e-43
27.8%
Matched Background (n=2,000)
All R48h $dTAG^V$-1↓ (n=1651)
%GC
<37%
37–41%
41–46%
46–53%
>53%
F
GC content: Downregulated genes in Fig. 2B vs. Expression-matched background
Mean GC content (%)
60 55 50 45
Matched background (n=1,966, 100 iter.)
R 48h $dTAG^V$-1↓ (n=1,639)
Matched background (n=1,966)
Genes (sorted by GC)
R 48h $dTAG^V$-1↓ (n=1,639)
Genes (sorted by GC)
-50 kb
TSS
TES
+50 kb
Gene distance (bp)
80 60 40 20
%GC

**Fig. S2. Effects of SRRM2 degradation on gene expression in unreactivated and reactivated cells.**

**(A)** Reactome pathway analysis of genes downregulated in unreactivated iSLK.BAC16 cells upon SRRM2 degradation for 48h. **(B and C)** Volcano plots of differential gene expression in reactivated cells at 12 and 24 hpr comparing $dTAG^V$-1 vs. DMSO. **(D)** Feature analysis of genes downregulated upon SRRM2 degradation in reactivated iSLK.BAC16 cells at 48 hpr. The comparison was done with respect to background matched by expression levels. **(E)** GC isochore breakdown of downregulated genes in reactivated samples at 48hpr. GC content was computed from a 100kb window centered on the gene’s midpoint. Sampling of the matched background genes was done over 100 iterations. **(F)** Metagene analysis of GC content of genes downregulated upon SRRM2 degradation in reactivated cells at 48 hpr.

### Fig. S3

A

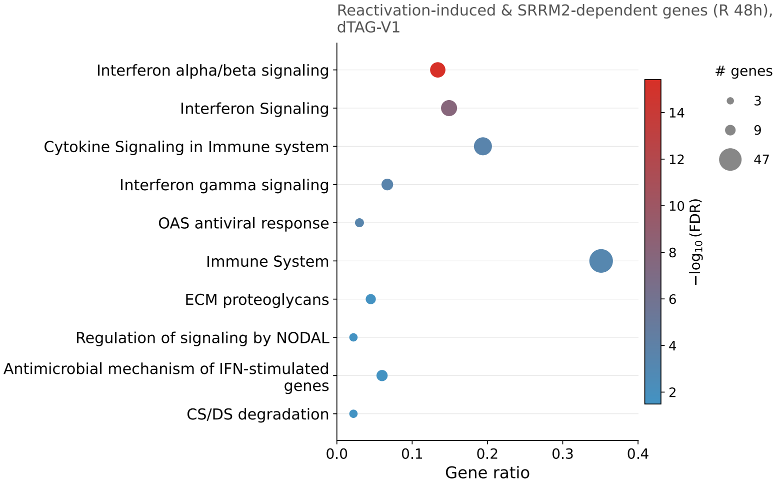

Reactivation-induced & SRRM2-dependent genes (R 48h), dTAG-V1
Interferon alpha/beta signaling
Interferon Signaling
Cytokine Signaling in Immune system
Interferon gamma signaling
OAS antiviral response
Immune System
ECM proteoglycans
Regulation of signaling by NODAL
Antimicrobial mechanism of IFN-stimulated genes
CS/DS degradation
0.0 0.1 0.2 0.3 0.4
Gene ratio
14 12 10 8 6 4 2
$-\log_{10}$(FDR)
### genes
3
9
47


B

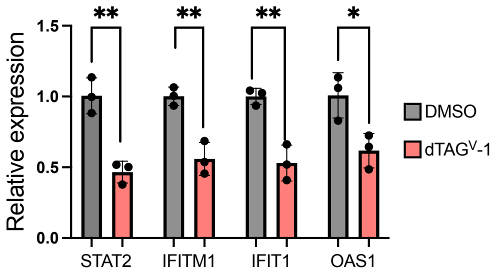

Relative expression
1.5 1.0 0.5 0.0
** ** ** *
STAT2 IFITM1 IFIT1 OAS1
DMSO
$dTAG^V$-1


C

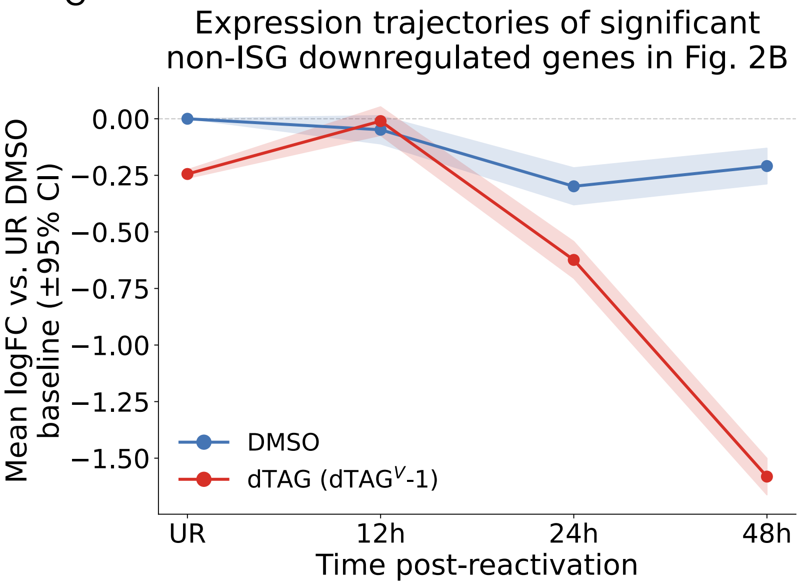

Expression trajectories of significant non-ISG downregulated genes in Fig. 2B
Mean logFC vs. UR DMSO baseline (±95% CI)
0.00 −0.25 −0.50 −0.75 −1.00 −1.25 −1.50
DMSO
dTAG ($dTAG^V$-1)
UR 12h 24h 48h
Time post-reactivation


D

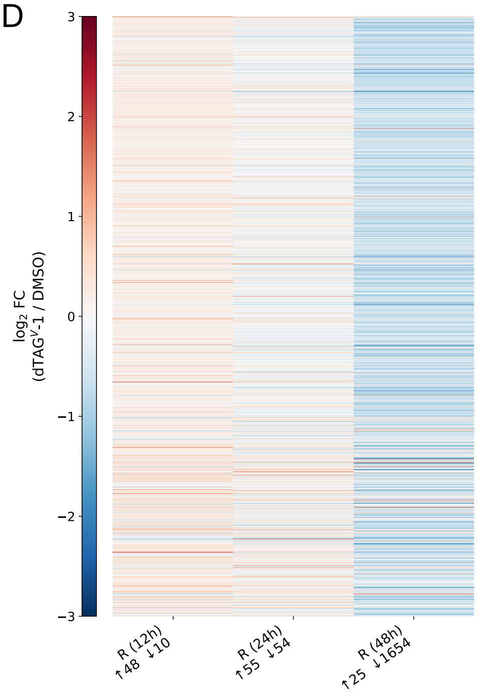

3 2 1 0 −1 −2 −3
$\log_2$ FC ($dTAG^V$-1 / DMSO)
R (12h) ↑48 ↓10
R (24h) ↑55 ↓54
R (48h) ↑25 ↓1654

**Fig. S3. SRRM2 degradation leads to global downregulation of ISG expression.**

**(A)** Reactome pathway analysis of genes that were induced upon KSHV reactivation but downregulated upon SRRM2 degradation. **(B)** RT-qPCR on select ISGs confirming downregulation due to SRRM2 degradation at 48 hpr. **(C)** Trajectory plot showing expression of non-ISG genes across the KSHV lytic cycle in $dTAG^V$-1(red) vs. DMSO (blue) treated cells. **(D)** Heatmap showing global gene expression changes across the KSHV lytic cycle irrespective of statistical thresholds.

### Fig. S4

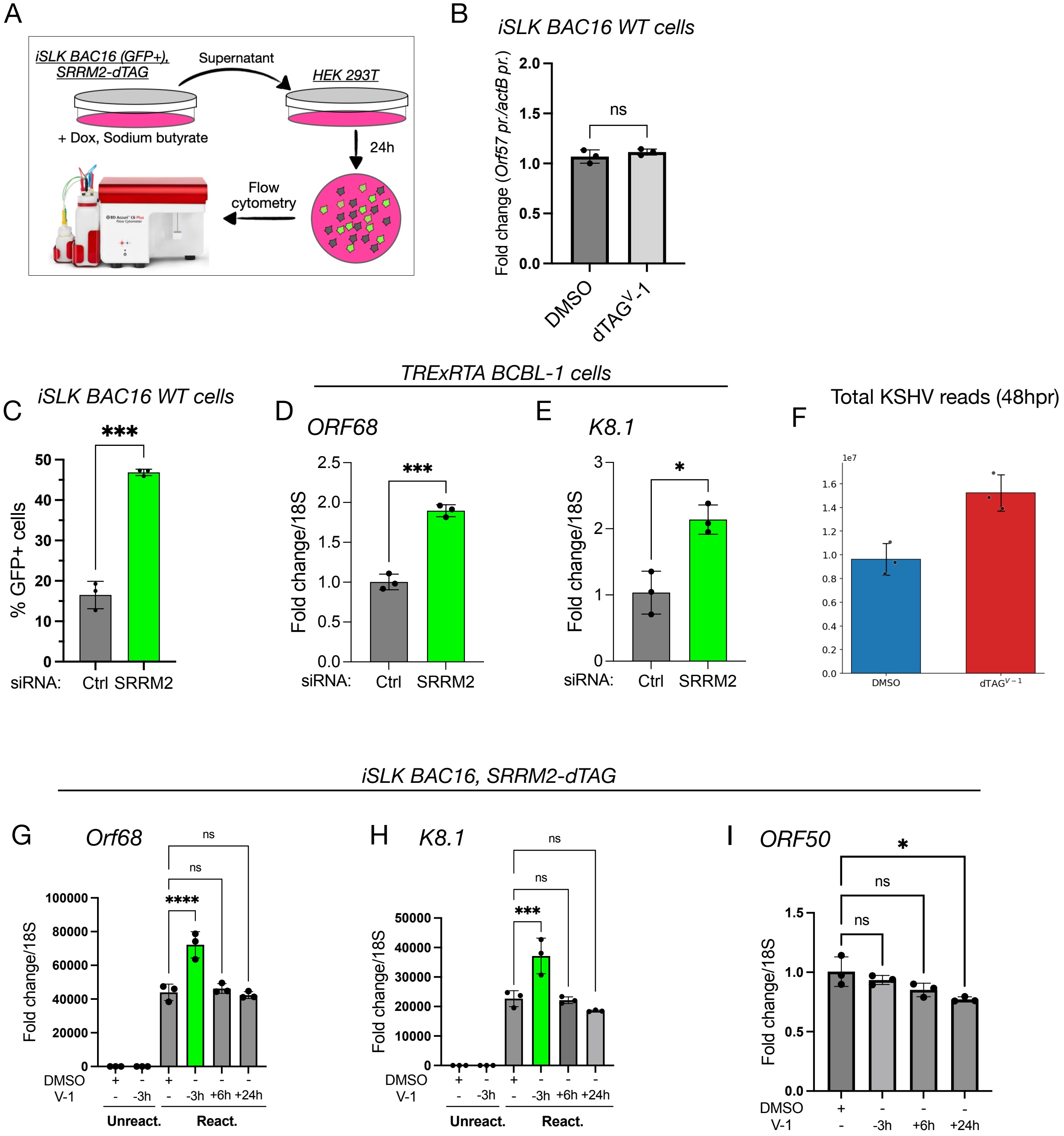


A
iSLK BAC16 (GFP+), SRRM2-dTAG
Supernatant
HEK 293T
+ Dox, Sodium butyrate
24h
Flow cytometry
BD Accuri C6 Plus
Flow Cytometer

B
iSLK BAC16 WT cells
Fold change (Orf57 pr./actB pr.)
2.0
1.5
1.0
0.5
0.0
ns
DMSO
$dTAG^V$-1

C
iSLK BAC16 WT cells
% GFP+ cells
50
40
30
20
10
0
***
siRNA: Ctrl SRRM2

TRExRTA BCBL-1 cells

D
ORF68
Fold change/18S
2.5
2.0
1.5
1.0
0.5
0.0
***
siRNA: Ctrl SRRM2

E
K8.1
Fold change/18S
3
2
1
0
*
siRNA: Ctrl SRRM2

F
Total KSHV reads (48hpr)
1e7
1.6
1.4
1.2
1.0
0.8
0.6
0.4
0.2
0.0
DMSO
$dTAG^{V-1}$

iSLK BAC16, SRRM2-dTAG

G
Orf68
Fold change/18S
100000
80000
60000
40000
20000
0
ns
ns
****
DMSO + - + - - -
V-1 - -3h - -3h +6h +24h
Unreact.
React.

H
K8.1
Fold change/18S
50000
40000
30000
20000
10000
0
ns
ns
***
DMSO + - + - - -
V-1 - -3h - -3h +6h +24h
Unreact.
React.

I
ORF50
Fold change/18S
1.5
1.0
0.5
0.0
*
ns
ns
DMSO + - - -
V-1 - -3h +6h +24h

**Fig. S4. SRRM2 degradation early in KSHV lytic cycle increases viral gene expression and infectious virion output.**

**(A)** A schematic of the supernatant transfer assay, which relies on the constitutively expressed GFP from the viral BAC as a readout of infectious virions. **(B)** Quantification of KSHV genome replication at 48 hpr in WT iSLK.BAC16 cells under DMSO and $dTAG^V$-1 treatment. **(C)** Quantification of infectious virion output from WT iSLK.BAC16 cells depleted of SRRM2 by siRNA. **(D and E)** Quantification of KSHV gene expression in KSHV-infected BCBL-1 TREx-RTA cells depleted of SRRM2 by siRNA. **(F)** Total KSHV read counts obtained from bulk RNAseq analysis at 48 hpr. **(G and H)** qPCR quantification of KSHV gene expression showing the dependence on the timing of SRRM2 degradation. **(I)** Quantification of ORF50 (RTA) expression under SRRM2 degradation at different time points with respect to reactivation.

### Fig. S5

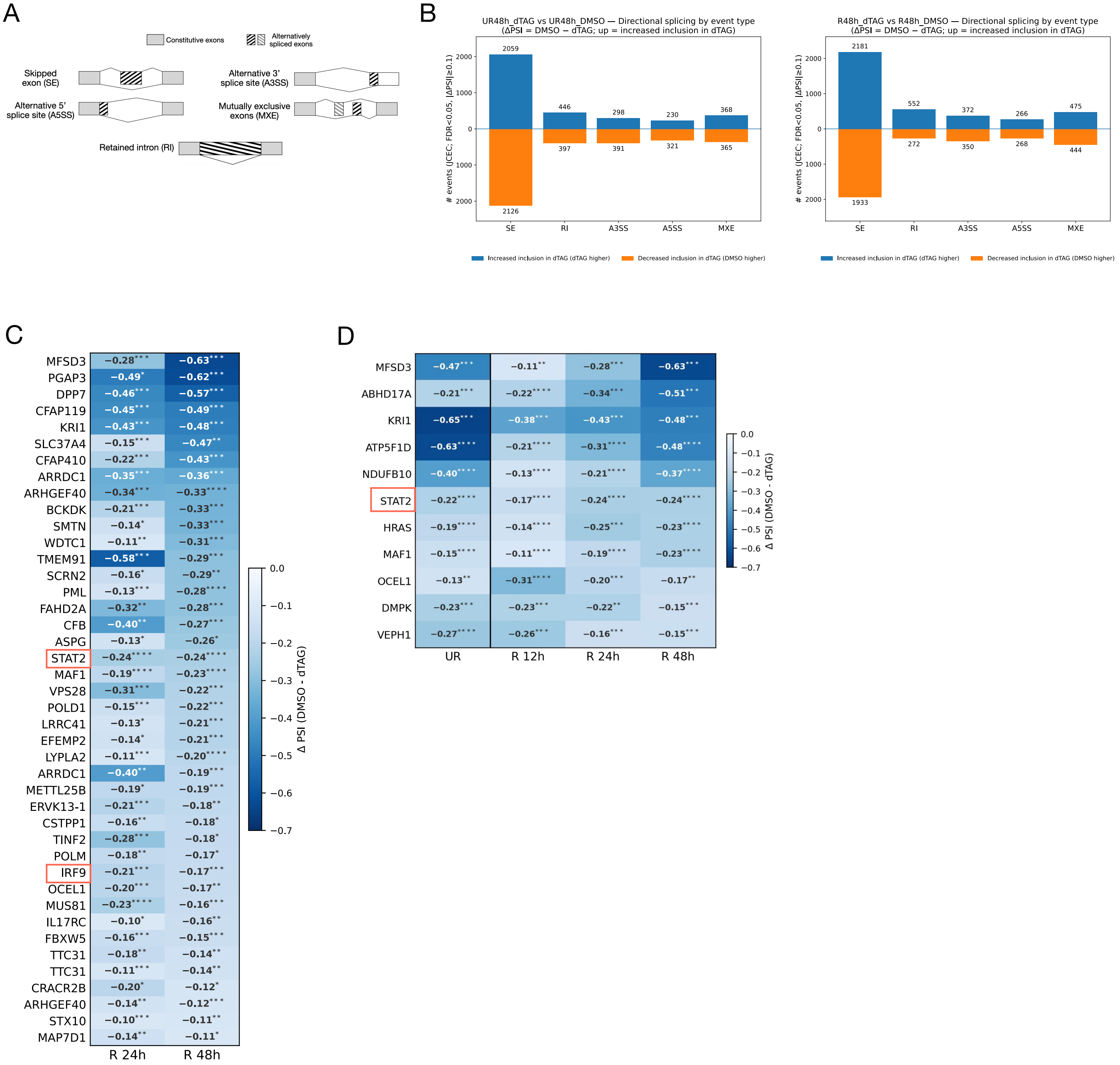



A) A schematic of splicing events quantified by rMATS tool.

B) A bidirectional plot of splicing changes induced by SRRM2 degradation in unreactivated (UR) or reactivated (R) samples at 48hpr.

C) A plot showing intron retention inclusion vs. exclusion in reactivated samples across all timepoints.

D)

**Fig. S5. SRRM2 degradation leads to increased intron retention in *STAT2*.**

**(A)** A schematic of splicing events quantified by rMATS. **(B)** Directional splicing plots from unreactivated and reactivated samples (48 hpr) comparing DMSO and $dTAG^V$-1 treatment (blue bars indicate increased inclusion under $dTAG^V$-1 treatment). **(C)** A heatmap of genes showing increased intron retention under SRRM2 degradation at 24 or 48 hpr. **(D)** A heatmap of genes showing consistent intron retention upon SRRM2 degradation in unreactivated and reactivated samples across all time points.

### Fig. S6

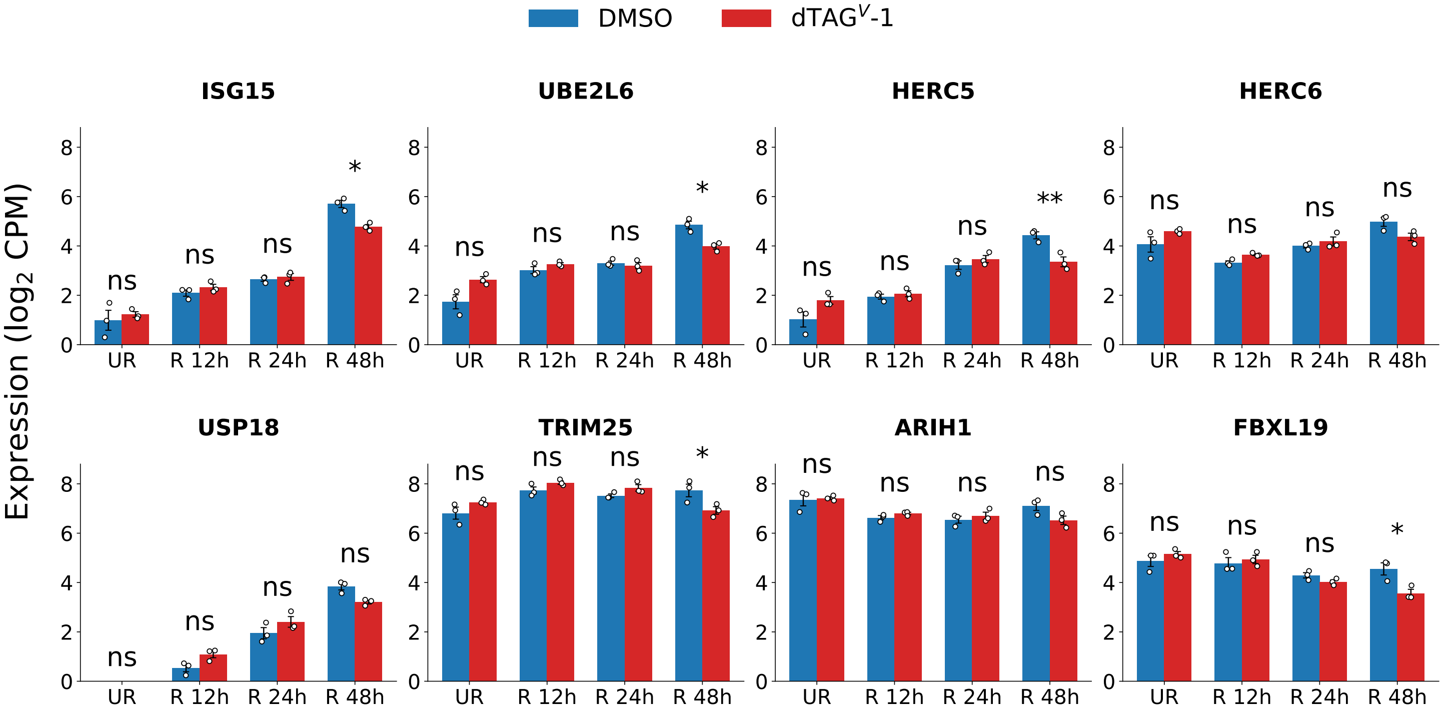

DMSO
dTAG$^V$-1
Expression ($\log_2$ CPM)
ISG15
0 2 4 6 8
ns ns ns *
UR R 12h R 24h R 48h
UBE2L6
0 2 4 6 8
ns ns ns *
UR R 12h R 24h R 48h
HERC5
0 2 4 6 8
ns ns ns **
UR R 12h R 24h R 48h
HERC6
0 2 4 6 8
ns ns ns ns
UR R 12h R 24h R 48h
USP18
0 2 4 6 8
ns ns ns ns
UR R 12h R 24h R 48h
TRIM25
0 2 4 6 8
ns ns ns *
UR R 12h R 24h R 48h
ARIH1
0 2 4 6 8
ns ns ns ns
UR R 12h R 24h R 48h
FBXL19
0 2 4 6 8
ns ns ns *
UR R 12h R 24h R 48h

**Fig. S6. SRRM2 degradation specifically affects UBA7 but not other components involved in ISGylation.**

**(A)** Expression profiles of all known ISGylation components from RNAseq data.
